# pyCurves: a modernized and expanded implementation of the Curves algorithm for DNA helical analysis

**DOI:** 10.64898/2026.12.01.770694

**Authors:** Jinsen Li, Remo Rohs

## Abstract

DNA shape provides a quantitative linkage between nucleotide sequence, molecular recognition, and genome regulation. The legacy Curves algorithm established an influential framework based on a global and deformable helical axis, but its requirements for a manually prepared topology, specialized input formats, and legacy Fortran77 code create barriers to integration with modern workflows. Here, we present pyCurves, a Python reimplementation and extension of Curves. pyCurves retains the global curvilinear-axis optimization while replacing derivatives with automatic differentiation and numerical optimization. It integrates PDB/mmCIF input, automatic topology inference, chemically modified nucleotides, machine-readable output, and workflows for experimental structures and molecular-dynamics trajectories. In a Protein Data Bank-scale benchmark, pyCurves expands structural coverage while reproducing Curves and Curves+ parameters for canonical DNA within the precision of the legacy output. Comparisons between globally optimized and locally smoothed axes show that these constructions provide distinct, non-interchangeable descriptions of DNA shape. To extend the analysis beyond canonical Watson–Crick base pairs, pyCurves introduces contact-geometry reference frames anchored to the interacting base edges. For molecular-dynamics trajectories, a vectorized in-memory pipeline using local-axis smoothing reduces the processing time relative to Curves+/Canal workflows. Together, pyCurves provides a compatible and extensible framework for analyzing DNA geometry across structure size and simulation scales.

## Introduction

Since the structure determination of the DNA double helix in 1953 (1), nucleic-acid geometry has remained central to understanding DNA sequence readout, protein–DNA recognition, and genome organization. Within duplex regions, nucleobases can be treated as rigid bodies arranged in a stacked helical structure. This representation allows DNA conformation to be summarized using a compact set of translational and rotational parameters describing intra-base-pair, base-pair-step (inter-base-pair), backbone, groove, and curvature geometry (2, 3). These parameters provide an interpretable bridge between atomic coordinates and biologically relevant DNA shape. In particular, minor-groove geometry contributes to shape readout by many DNA-binding proteins (4–6). High-throughput binding affinity measurements across *Drosophila* transcription factors (TFs) subsequently showed that shape readout is broadly used across DNA-binding-domain families rather than being restricted to a few well-characterized complexes (7). Experimental structures of DNA with mismatched base pairs demonstrated that the energetic cost of deforming DNA is itself a major determinant of TF–DNA recognition and can convert otherwise weak sites into high-affinity binding sites (8).

At the genomic scale, incorporating DNA shape in machine learning models improved binding affinity and/or specificity prediction across TFs and helped distinguish protein family members that recognize similar sequence motifs (9–13). The utility of these descriptors also extends beyond TFs: inclusion of DNA-shape features improved models of CRISPR–Cas9 activity and off-target recognition (14). Recent computational developments have further expanded these applications by predicting sequence-dependent DNA shape with extended flanking contexts (15), and by using three-dimensional protein–DNA geometry to infer binding specificity from experimental or predicted complexes (16).

Several software lineages have shaped modern nucleic acid structural analysis. The Curves program, developed by Richard Lavery and Heinz Sklenar (3), was an early and influential framework for analyzing nucleic acid structures. A key innovation of Curves was its treatment of DNA as a curvilinear helix rather than as a structure organized around a linear helical axis. By optimizing a curved helical path through the molecule, Curves enabled DNA shape to be described in both local and global parameters (2, 3). Local parameters describe the relative geometry of interacting bases or base pairs and are closely tied to reconstruction of the atomic structure. Global parameters, in contrast, report base and base-pair geometry relative to the optimized curvilinear helical axis. These global descriptors are especially useful for curved, kinked, protein-bound, or otherwise severely deformed DNA, where the topology of the helical axis itself carries important structural information.

In parallel, the 3DNA/X3DNA and DSSR ecosystem has been widely adopted for standardized nucleic-acid annotation and local geometry analysis (17, 18). X3DNA provides a robust workflow for base-pair identification, rigid-body analysis, and structure reconstruction, whereas DSSR extends structural annotation to RNA, modified nucleotides, noncanonical base pairs, and higher-order motifs. Web 3DNA and the DSSR–PyMOL integration further provide browser-based and interactive visualization workflows (19, 20).

Curves+ was developed as a successor to the original Curves program (21). It adopted the standardized Tsukuba base-reference conventions (22), simplified the output, changed groove-geometry measurements, and introduced a faster deterministic smooth-axis construction that avoids the original global-axis minimization. Curves+ also expanded practical support for structural and simulation trajectory analysis, including broken backbone or unequal lengths of strands, ligand and ion analysis, and molecular dynamics (MD) trajectory input. Its companion program Canal was designed to summarize Curves+ trajectory output, providing time-series statistics, histograms, circular statistics for angular variables, and conformer population analyses. Together, Curves+ and Canal made Curves-style DNA shape analysis more accessible for MD studies, although Curves+ replaced the original global optimization with a locally constructed smooth axis. Several large-scale MD simulation data of B-DNA structures, which provide valuable resources, were analyzed by Curves+ (23, 24).

Despite their lasting influence on the field, the original Curves-family programs present several practical limitations for contemporary structural biology studies. The legacy Curves algorithm (2, 3) includes the powerful curvilinear-axis optimization that is valuable for curved and protein-bound DNA, but the Fortran77 implementation is difficult to maintain, extend, compile, and integrate into modern analysis pipelines. Curves+ (21), written in Fortran90 without using the newer dynamic memory allocation for its core arrays, retains a well-defined curvilinear axis but replaced the original global least-squares axis optimization with a locally constructed smooth axis and relies on companion tools such as Canal for trajectory statistics. In both cases, modern workflows often require additional preprocessing and postprocessing: users must prepare topology/input files, handle PDB/mmCIF inconsistencies, map modified bases, identify noncanonical base pairs, parse text-heavy outputs, and combine results with other tools such as DSSR/X3DNA for annotation. These requirements complicate analysis at scale, whether the structures are experimentally determined and deposited in the Protein Data Bank (PDB) (25), generated by biomolecular structure-prediction models such as AlphaFold 3 (26) or sampled from MD simulations.

These workflow limitations have increasingly become barriers as nucleic-acid structural datasets have grown in both size and structural and chemical variety. Structures may contain modified bases, RNA/DNA hybrids, mismatched base pairs, noncanonical base pairing geometries such as Hoogsteen or reverse-Hoogsteen, multi-strand assemblies, protein-bound DNA, nucleosomes, and very long MD trajectories. A modern DNA-shape analysis tool must therefore do more than just reproduce classical helical parameters. It should infer topology directly from structure files, preserve information about unusual base pairing geometries, support standard reference-frame conventions, retain global curvilinear shape descriptors when they are biologically informative, and provide output formats that are both human-readable and immediately usable in computational analysis.

To address these urgent needs by redesigning, expanding, and enabling continued use the legacy software, we developed pyCurves, a Python implementation and extension of the original Curves framework. pyCurves preserves the interpretability of Curves-style helical analysis while rebuilding the workflow around modern scientific Python. It supports direct PDB/mmCIF input, automatic topology inference, modified-base handling, noncanonical base pairing annotations, standardized Tsukuba reference-frame conventions (22), local and global shape parameters, groove geometry, backbone parameters, curvature analysis, visualization, and JSON/CSV output designed for downstream analysis. For MD trajectories, pyCurves provides frame-by-frame global-axis optimization as well as a vectorized batch mode based on local-axis smoothing. We evaluated pyCurves through a PDB-scale compatibility benchmark, a systematic analysis of noncanonical base-pair geometry, and trajectory-scale comparisons of global and locally smoothed helical axes.

## Materials and Methods

### pyCurves workflow

pyCurves processes a structure through four connected stages: coordinate input, optional topology inference, geometric analysis, and result output (Figure 1A). pyCurves assigns atomic coordinates to nucleotide levels, represents each nucleotide with a fitted reference frame, and uses the resulting base and base-pair frames to calculate rigid-body parameters and a curvilinear helical path. The same geometry engine can be used through the Python API or command-line interface. Detailed thresholds, special-case branches, and implementation options are described in Supplementary Materials and Methods. Unless otherwise stated, pyCurves uses standard base-reference frames together with global curvilinear-axis optimization. Curves compatibility analyses utilize legacy frames and the global axis, whereas Curves+ compatibility analyses use standard frames and local-axis smoothing.

**Figure 1.**
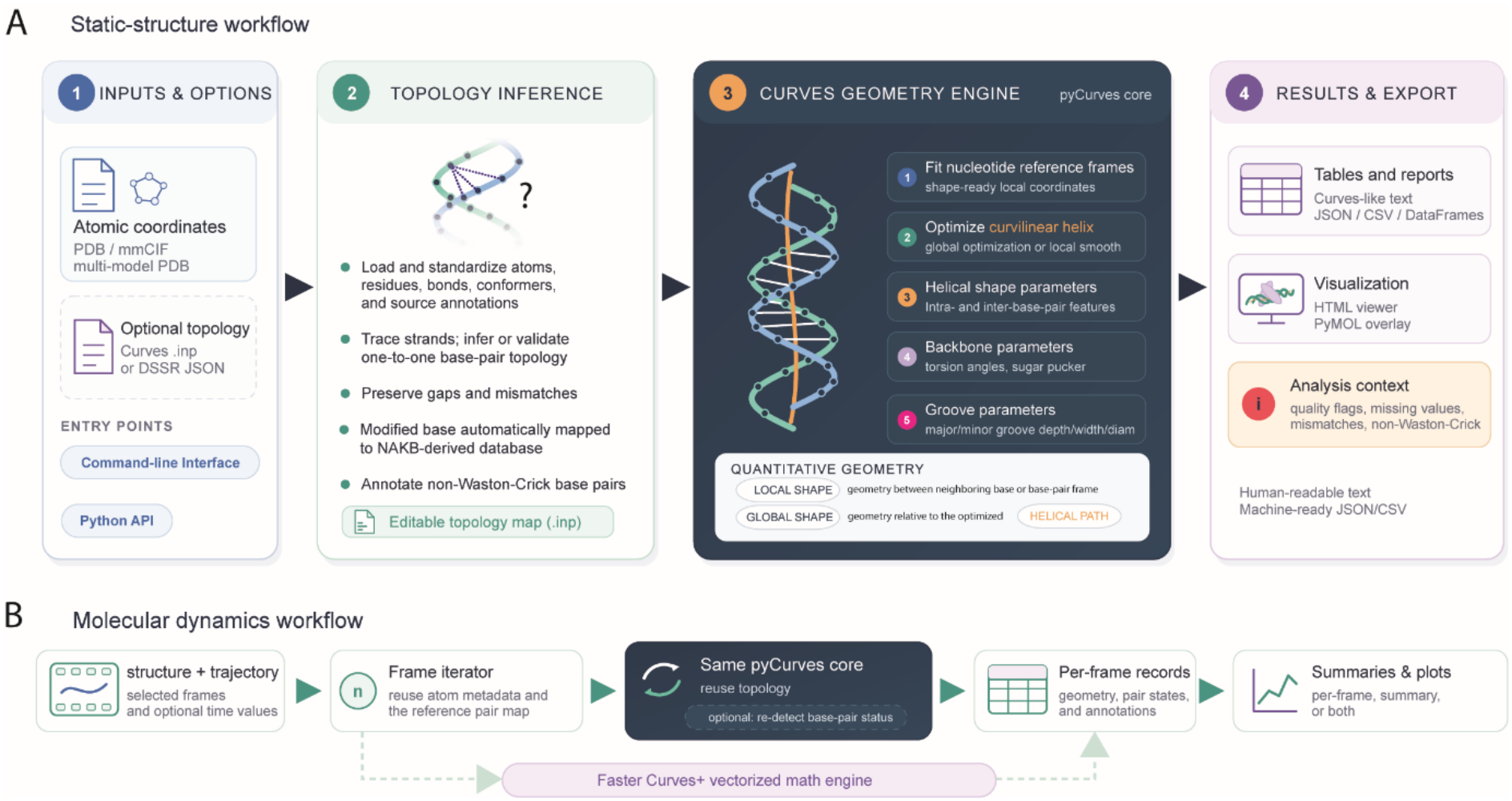
pyCurves workflow. A. pyCurves workflow to process a static structure input. B. pyCurves workflow to process a molecular dynamics trajectory input.

### Input and topology definition

Atomic coordinates are read from structures in PDB or PDB/mmCIF input formats and organized into nucleotide levels according to a Curves-style topology. For each nucleotide *i* on strand *s*, the input defines a residue identity, a strand assignment, and, when applicable, a paired nucleotide on the complementary strand. The structure is therefore represented as a set of atomic coordinates

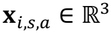

where *i* is the nucleotide level, *s* is the strand index, and *a* indexes atoms used for base fitting, backbone analysis, or groove analysis. A zero in a topology row denotes an unoccupied partner.

### Automatic topology inference

Nucleotide residues are identified from their residue names and atomic composition. Standard residue aliases and a curated modified-nucleotide mapping downloaded from the Nucleic Acid Knowledgebase (NAKB) (27) are used to assign recognized residues to their parent bases (A, C, G, T, or U) for topology inference and geometric analysis, while the original residue names are retained for annotation. Polymer strands are then traced using chain identity, residue order, sugar–sugar separation, and phosphodiester connectivity.

Candidate base pairs between distinct strands are detected from standard base-frame geometry and heavy-atom contact patterns. Source annotations, when available, are treated as reference-topology anchors. Candidates are ranked hierarchically, prioritizing source-annotated pairs, recognized Watson–Crick or wobble base-pair contacts, Hoogsteen base-pair contacts, confident Leontis–Westhof (LW) geometry assignments (28), and generic noncanonical contacts. A one-to-one constraint restricts each nucleotide to a single partner. The selected base pairs establish the relative strand direction and base pairing register; explicit gaps are introduced for bulges and unpaired nucleotides.

LW geometry families are assigned independently of base-pair identity by comparing fitted base-frame geometry with FR3D-derived envelopes (29) covering all 18 directed cis/trans combinations of the Watson–Crick, Hoogsteen, and sugar edges of a nucleobase. Ambiguous assignments are left unclassified. Reference topology, coordinate-observed base pairing, and the geometry used for parameter calculation are stored separately so that an external annotation is not reported as a coordinate observation. Numerical thresholds, ranking criteria, register-recovery procedures, and modified-base handling are described in Supplementary Materials and Methods. Outside the duplex-only benchmark mode, the general inferrer additionally recognizes selected unbranched stacks containing two to four bases per level.

### Base fitting and standard reference frames

Each mapped nucleotide is fitted to a parent-base template by an unweighted rigid-body least-squares superposition. Let *A*_*i*,s_ denote the atoms shared by the observed residue and template, observed coordinates **x** and template coordinates **q**. The rotation **R**_*i*,s_ *∈ SO*(3) and translation *t*_*i*,s_ are obtained by minimizing

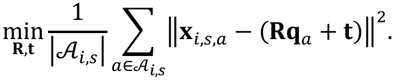

The fitted base origin and axes are then obtained by applying the same rigid transform to the reference base frame:

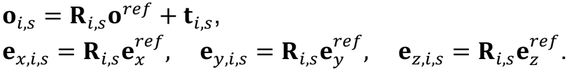

For the standard frame option (Tsukuba convention)(22), **o**^ref^ and 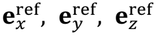 define the standard base frame. Equivalently, pyCurves reconstructs this frame from the fitted C1′, glycosidic, and base-plane-defining template atoms using the standard frame construction. The resulting axes form a right-handed orthonormal basis, with **e**_*z,i,s*_ normal to the base plane. These single-base frames provide the starting coordinate systems from which base-pair, base-pair-step, and single-strand step parameters are constructed.

### Contact-geometry reference frame for noncanonical base-pairs

Rigid-body parameters depend on the selected reference frames as well as on the atomic coordinates. Standard base frames orient the Watson–Crick edge consistently and are therefore appropriate for canonical cWW (bases interacting at their Watson edges with glycosidic angles in cis-conformation) base pairs. For base pairs involving Hoogsteen or sugar base edges, direct comparison of these frames can introduce large rotations or sign discontinuities that reflect the change in interacting edges, or orientation of a nucleobase with respect to its complementary base, rather than deformation of the base pair. To remove this edge-dependent ambiguity, pyCurves canonicalizes noncanonical base pairs using contact-geometry reference frames.

Pair geometry was specified in the topology file using an LW tag of the form [*cE*_1_*E*_2_] or [*tE*_1_*E*_2_], where

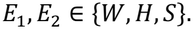

For an explicitly referenced non-cWW base pair, pyCurves constructs a separate interaction frame for each base. Let

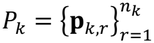

denote the coordinates of the atoms defining the interacting base edge of member *k*. The frame origin is placed at their centroid, the *z* axis retains the fitted base normal, and the edge coordinates are projected into the fitted base plane:

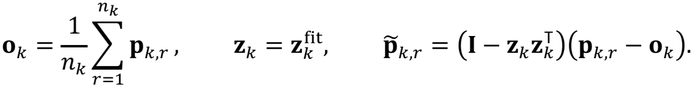

The *x* axis is defined by the leading principal direction of the projected edge coordinates, and the *y* axis completes a right-handed frame:

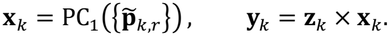

The initial sign of **x**_*k*_ is chosen to agree with the fitted *x* axis. Because the interacting edge defines an axis line rather than a directional vector, **x**_*k*_ and **y**_*k*_ are reversed together when necessary so that

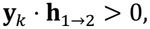

where **h**_1→2_ is the directed inter-base-pair contact vector from the first base to its paired base. The two member frames are constructed independently.

The partner frame is oriented according to the parallel or antiparallel relationship implied by the directed LW family. Remaining normal and axis-sign ambiguities are resolved using the continuity procedures described in Supplementary Materials and Methods. Examples of different noncanonical base pairs can be classified based on contact-geometry reference to standard reference frame (Supplementary Figure S1). Because the contact-frame origins lie at the interacting edges, contact-frame Stretch contains a convention-dependent offset related to inter-edge separation and is not directly comparable with standard-frame Stretch.

### Global curvilinear helical-axis optimization

The legacy Curves global helical axis is represented at each nucleotide level by four optimized quantities:

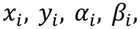

corresponding to *x*-displacement (X-disp), *y*-displacement (Y-disp), inclination (Inc), and tip (Tip). These four parameters define the local axis point and direction. A displacement along the axis is not optimized because translating a point along its own axis direction does not define a new axis line. Starting from the fitted local frame, the local axis direction **u**_i_ is generated by two rotations. In simplified notation,

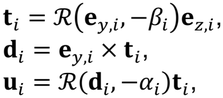

where ℛ (*a, θ*) denotes a rotation by angle *θ* around axis **a**. A second transverse direction is

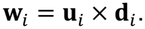

The axis point **h**_*i*_ is then defined by the two transverse displacements:

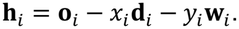

Thus *x*_*i*_ and *y*_*i*_ move the axis in the plane perpendicular to the local axis direction, while *α*_*i*_ and *β*_*i*_ rotate the axis direction.

The optimized axis minimizes a smoothness objective. Let

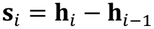

be the axis step vector. Curves penalizes changes in projected axis direction, changes in projected transverse displacement, axis kinking, and off-axis displacement between adjacent levels. A compact form is

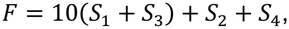

where

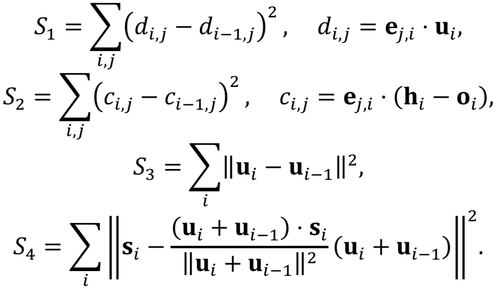

The first two terms keep the axis consistently positioned relative to consecutive base frames, while the last two terms enforce a smooth curvilinear axis path. This is exactly the mathematics behind the legacy Curves (2, 3). However, the legacy Curves minimizes this objective using hand-derived derivatives and an iterative minimization procedure. pyCurves replaces the hand-derived derivatives with 64-bit automatic differentiation in JAX and minimizes the objective using the Broyden–Fletcher–Goldfarb–Shanno (BFGS) algorithm implemented in SciPy. For local helical axis smoothing, see Supplementary Materials and Methods.

### Helical shape parameter calculation

After axis optimization, DNA shape parameters are calculated either in local base/base-pair frames or relative to the optimized global helical axis.

For two adjacent frames *i* −1 and *i*, with origins **o**_*i*−1_, **o**_*i*_ and rotation matrices **R**_*i−1*_, **R**_*i*_, the relative translation is

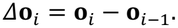

The relative rotation is

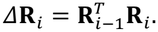

A mid-step frame **M**_i_ is used to express translational and rotational parameters. The translational step parameters are

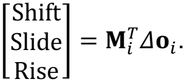

The rotational step parameters are obtained from the rotation vector associated with *ΔR*_*i*_:

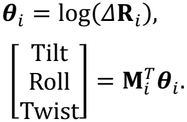

For intra-base-pair or base-base parameters, the same rigid-body decomposition is applied to the two bases of a base pair, yielding shear, stretch, stagger, buckle, propeller, and opening. In this case, the translations and rotations are expressed in the base-pair mid-frame rather than the base-pair-step frame.

After construction of the helical path, a level-specific axis frame is defined from the axis point and tangent. Axis-referenced (“global”) parameters are obtained by expressing each fitted base or base-pair frame relative to this axis frame; the axis can be generated either by global Curves optimization or by local Curves+ smoothing (When local-axis smoothing was selected, the resulting axis is retained for axis-referenced calculations and comparisons, but quantities specific to the globally optimized Curves axis are not reported.). In contrast, local intra-base-pair and base-pair-step parameters are calculated directly from the relative transformation between the corresponding base or base-pair frames and are independent of the helical axis. Thus, global parameters describe the position and orientation of a base or base pair with respect to the selected curvilinear path, whereas local parameters describe relative geometry within a base pair or between adjacent levels.

### Curvature, groove, and backbone parameters

The optimized axis is summarized by its path length, end-to-end distance, percentage shortening, two terminal bend measures, and the displacement and signed bending direction of each interior axis point relative to the end-to-end chord. Complete definitions are provided in Supplementary Materials and Methods. Groove dimensions are calculated using the legacy Curves procedure from interpolated backbone and axis traces, whereas backbone torsion and sugar pseudorotation angles are calculated from the molecular connectivity graph.

### Output generation

The final output reports fitted base geometry, optimized global-axis coordinates, local and global helical parameters, backbone torsions/sugar puckering, groove parameters, and curvature summaries. In pyCurves, these values can be written in a legacy Curves-like text format or in a structured JSON or CSV format for downstream analysis. Unavailable values are represented as JSON null values or empty CSV fields.

### pyCurves Molecular Dynamics trajectory analyzer

pyCurves natively supports MD simulation analyses (Figure 1B) and two pipelines are provided. pyCurves-MD is a simple per-frame loop for selected frames in the data (Figure 1B). In this pipeline, anything from the static workflow can be used, including global helical axis optimization. It is worth noting that it allows the topology engine to examine and report MD frames for missing base-pairs, non-canonical pairing geometry as well. To speed up the time-consuming global axis minimization, a warm start can be applied so the next frame uses the previous frame’s optimized helical path as initial value. Multiprocessing is also available.

The second pipeline is a batched version (pycurves-md-batch) which vectorizes all the axis smoothing, shape parameter, and groove geometry calculations. This pipeline should be used if only local DNA shape parameters are needed and computing speed is a concern. For detailed descriptions, see Supplementary Materials and Methods.

### pyCurves JSON payload viewer

pyCurves has the option to write additional payload into the JSON file to generate visualizations. The generated payload can be fed into pyCurves add-on tools to generate an HTML viewer or a PyMOL overlay file. The HTML viewer contains a 3D molecular viewer using 3Dmol, with the calculated helical parameters on the left of the screen. Clicking on the helical parameters will illustrate the bases used in calculating it.

### PDB test dataset curation

Protein–DNA complexes were identified from a local mirror of the PDB (snapshot date 10/29/2025) using Gemmi (30). Deposited biological assemblies were reconstructed when assembly definitions were available; otherwise, the first model of the asymmetric unit was used. DNA chains were recognized from deoxyribonucleotide identities, while RNA-like chains were excluded for this test dataset. Protein chains were identified from peptide-backbone atoms or recognized non-standard amino acids. An entry was retained when it contained both protein and DNA and at least one non-hydrogen protein atom was within 4.0 Å of any DNA atom in any biological assembly.

### Additional pre- and post-processing of PDB/mmCIF files for Curves/Curves+

Curves and Curves+ do not directly accept mmCIF file formats or compressed mmCIF coordinate files and require program-specific .INP input files. To ensure that all three programs analyze the same DNA segments, the pyCurves-inferred strand maps are used as the authoritative definitions of strand identity, direction, pairing register, and gaps. The deposited coordinates are read with Gemmi and converted to temporary legacy PDB files. Biological-assembly or crystallographic symmetry mates required by the selected base pairs are generated before conversion, and alternate conformations and duplicate atom names have to be resolved explicitly.

Further transformations are required because the legacy PDB format supports only one-character chain identifiers and three-character residue names. Multi-character mmCIF chain identifiers are replaced with stable aliases, participating DNA residues are renumbered, and the .INP residue lists are rewritten accordingly. Recognized modified nucleotides have to be identified before residue-name truncation, mapped to their canonical parent bases, and, when necessary, converted from HETATM to ATOM records because the legacy Curves program ignores HETATM entries. Curves and Curves+ additionally require different nucleotide naming conventions and different .INP dialects. Proteins, ligands, solvent, RNA, and unrelated nucleic-acid chains are removed while intervening and flanking DNA residues are retained to preserve the covalent context needed for backbone calculations.

Each converted analysis is executed in an isolated working directory, with the required Curves+ library files staged locally. A maximum runtime of 600 s is imposed per program and analysis. Return codes, standard output, standard error, and .lis files are inspected because process termination alone does not guarantee a complete result. A run was accepted only when no fatal diagnostic is detected and the .lis file is nonempty and contains the expected completed-analysis header. Thus, although Curves and Curves+ calculations can be automated for this benchmark, doing so requires extensive format conversion, residue remapping, program-specific input generation, execution management, and output validation that were unnecessary in the native pyCurves workflow.

### Numerical agreement metrics

Numerical agreement is quantified using mean absolute error (MAE), Lin’s concordance correlation coefficient (CCC) (31), and the fraction of matched observations within the reporting precision of the corresponding legacy output. Angular differences are evaluated as the shortest signed distance on a 360º circle.

### Software development and AI-assisted coding

Fortran code translation, code generation, debugging, and refactoring for the computational pipeline were assisted by AI coding agents, including OpenAI Codex and Anthropic Claude. All AI-generated and AI-modified scripts were manually inspected, unit-tested, and validated against benchmark datasets by the authors. The authors directed all algorithmic design decisions and take full responsibility for the functionality of the software and the accuracy of all computational results.

## Results

### pyCurves reproduces Curves/Curves+ derived helical parameters with expanded coverage and automation

To ascertain that pyCurves is a validated successor of the legacy Curves DNA helical analyzer, we first assessed whether they agree with each other for input that is processable by the legacy software. To test the limits of each approach, we screened all PDB entries that were available as of 29 October 2025 to identify protein–DNA complexes suitable for double-stranded DNA (dsDNA) structure analysis. This screen yielded 9,717 candidate PDB entries (see Materials and Methods). Automatic topology inference (duplex only mode) was successfully run for 9,698 entries (19 cases failed, see Supplementary Table S1 for reasons), yielding 17,729 candidate analyses because one PDB entry could contain multiple DNA duplexes. Analyses were retained only when the input described at least two strands and contained at least five actual base pairs. Thus, we excluded 2,060 single-stranded DNA analyses, 1,537 analyses containing fewer than five base pairs, and PDB entry 1PH1 (a quadruplex formed by dsDNA, correctly processed if pyCurves does not run in duplex-only mode). The final dataset therefore comprised 14,131 duplex analyses from 8,659 unique PDB entries, with a median duplex length of 13 base pairs (range of 5–1,337 bp) (Supplementary Figure S2). pyCurves successfully completed 14,131/14,131 analyses (100.0%), compared with 12,469/14,131 analyses for Curves (88.2%) and 13,658/14,131 analyses for Curves+ (96.7%) after the PDB/mmCIF formatted structures were extensively preprocessed (see Materials and Methods) (Supplementary Figure S3). The output .lis files were parsed with custom Python scripts (see Supplementary Materials and Methods).

Different base pair levels can be categorized into either canonical or noncanonical base pairing. If an entry contains only canonical base pairs without any gaps or missing base pairing partners, the entry is also categorized as canonical entry. For compatibility measurement, only canonical entries were considered. Among the canonical entries, pyCurves reproduced the corresponding Curves and Curves+ helical shape parameters within the numerical precision of the legacy text outputs (Figure 2B). The larger angular MAE primarily reflects the one-decimal precision of the Curves+ output, compared with two decimals in Curves. pyCurves in Curves mode uses a legacy frame convention and global curvilinear helical axis optimization, while pyCurves in Curves+ mode uses the standardized Tsukuba frame convention (22) and local curvilinear axis smoothing (21). Axis, backbone, and local/global helical parameters showed CCC values near 1.0 and agreement within the expected reporting tolerance for approximately 98–100% of matched observations (Supplementary Figures S4–S10). pyCurves did not implement the modified groove calculation in Curves+ (21), so the groove calculation only broadly matches Curves (Supplementary Figures S11–S12). There is no combination of the standard frame and global curvilinear optimization in Curves and Curves+, which is the default mode of pyCurves. We demonstrated that the globally optimized helical point and direction is different from the locally smoothed ones (Figure 2C) (21). Agreement between the two axis constructions varied substantially among parameters: CCC values were 0.748 Å for *x*-displacement, 0.197 Å for *y*-displacement, 0.420º for inclination, and 0.163º for tip. Fewer than 1% of paired observations fell within the reporting tolerances, demonstrating that the two axis constructions are not numerically interchangeable.

**Figure 2.**
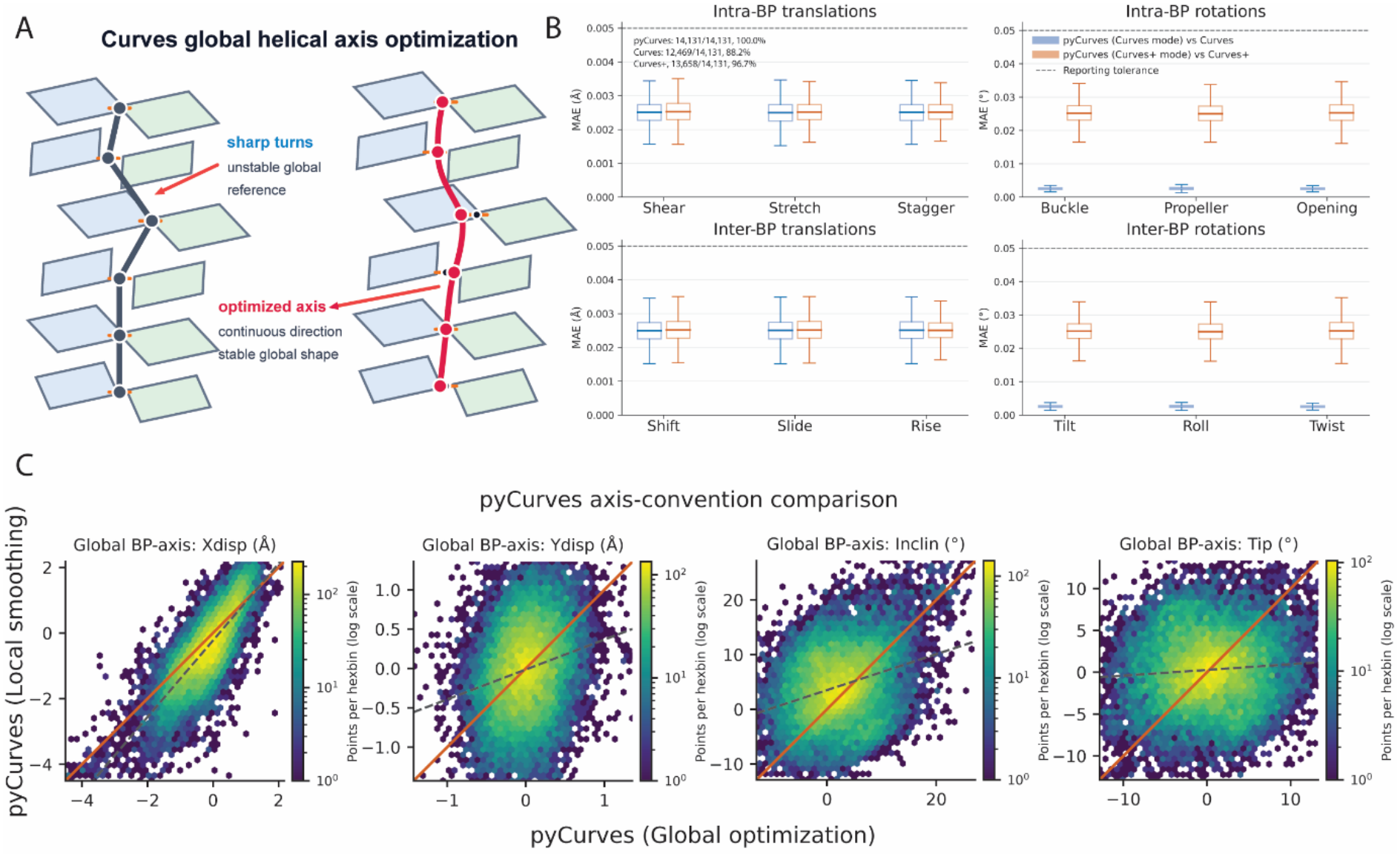
Comparison of pyCurves with Curves/Curves+. A. Schematic figure of global curvilinear helical path optimization. B. Helical shape parameter results of pyCurves compared to legacy Curves and Curves+ data. Whiskers extend to 1.5 × interquartile range (IQR). Total structural input count (PDB ID count) in comparisons with Curves and Curves+ is 3,494 and 3,781, respectively. The mean absolute error (MAE) is calculated per PDB ID summarized over all duplexes in the same structure for all base pair levels. C. Axis parameter comparison between global curvilinear helical path optimization and local axis smoothing algorithms for 14,131 retained duplexes gathered from the PDB. Total number of data points used is 117,723. Concordance correlation coefficients (CCC) from left to right panels are 0.748, 0.197, 0.420, and 0.163, respectively. MAE from left to right panels are 0.544, 0.451, 5.79, and 4.76. Percentage of dots that are within tolerance is 0.8%, 0.9%, 0.7%, and 0.8%. Number of clipped dots is 341, 479, 397, and 428.

### pyCurves extends DNA shape analysis to noncanonical base pairs

Using a reference frame to fit a base is a deterministic approach to standardize DNA base positioning and orientation, as the coordinate triads are placed at the center of canonical base pairs. However, this definition was designed to fit standard Watson–Crick base pairing. Nucleic acids base pairing can be noncanonical, which can play an important role in gene regulation, such as in p53 binding with Hoogsteen base pairing occurring at multiple nucleotide positions (8, 32).

Noncanonical base pairing can usually be represented as Leontis–Westhof (LW) geometry families by denoting the interacting base edges and glycosidic bonds (28). Among 327,469 resolved base-pair levels, 316,484 (96.6%) had canonical Watson–Crick identities and 10,985 (3.4%) had noncanonical identities. Among canonical-identity base pairs, 715 adopted non-cWW geometry. Noncanonical-identity pairs were more heterogeneous, including cWW, non-cWW, and unresolved geometries (Supplementary Figure S13). When the interacting base edge is not the Watson–Crick base edge, the standard reference frame will be rotated. When the glycosidic bond direction is in syn conformation, the standard reference frame normal will be rotated by approximately 180º around the vertical glycosidic bond. In both scenarios, extreme DNA shape values dominated by frame convention will be printed if the Watson–Crick reference frame is in use. The numbers are still valid and useful for B-DNA structure rebuilding purposes (17), as the relative positioning of the base pairs are explicit. These values remain mathematically well defined, but their interpretation can be dominated by the change in interacting base edge or glycosidic bond orientation rather than by deformation within a common base pairing geometry.

Establishing a reference frame for each type of noncanonical base pairing is not straightforward. Therefore, in this study, we aim to re-express such structures using a contact-geometry reference frame. During the automatic topology inference, noncanonical base pairing will be marked with LW-family tags. The tag guides pyCurves downstream calculation to apply contact-geometry reference frame for these base pairs, instead of canonical reference frame (see Materials and Methods and Supplementary Materials and Methods for detailed algorithms).

Here, we present an intuitive case study of the p53–DNA complex (PDB ID 3KZ8) (32). In this structure, it has been observed that p53 interacts with DNA response elements with the A/T base pairs at the center of each half site appearing in Hoogsteen base pairing mode (Figure 3A). Hoogsteen base pairing is characterized by the purine being flipped 180º around the glycosidic bond (from anti to syn conformation), exposing the Hoogsteen edge to form hydrogen bonds with the corresponding pyrimidine base (Figure 3B). The standard reference frame triad will then be flipped away from the center (Figure 3B), leading to large rotation angles. The proposed contact geometry frame relocates the frame triad back to the hydrogen-bonding edge and reset the directions aligned with that edge. In the p53–DNA complex, the contact-geometry frame produced an Opening angle of 4.3° instead of –66.6º in the standard reference frame.

**Figure 3.**
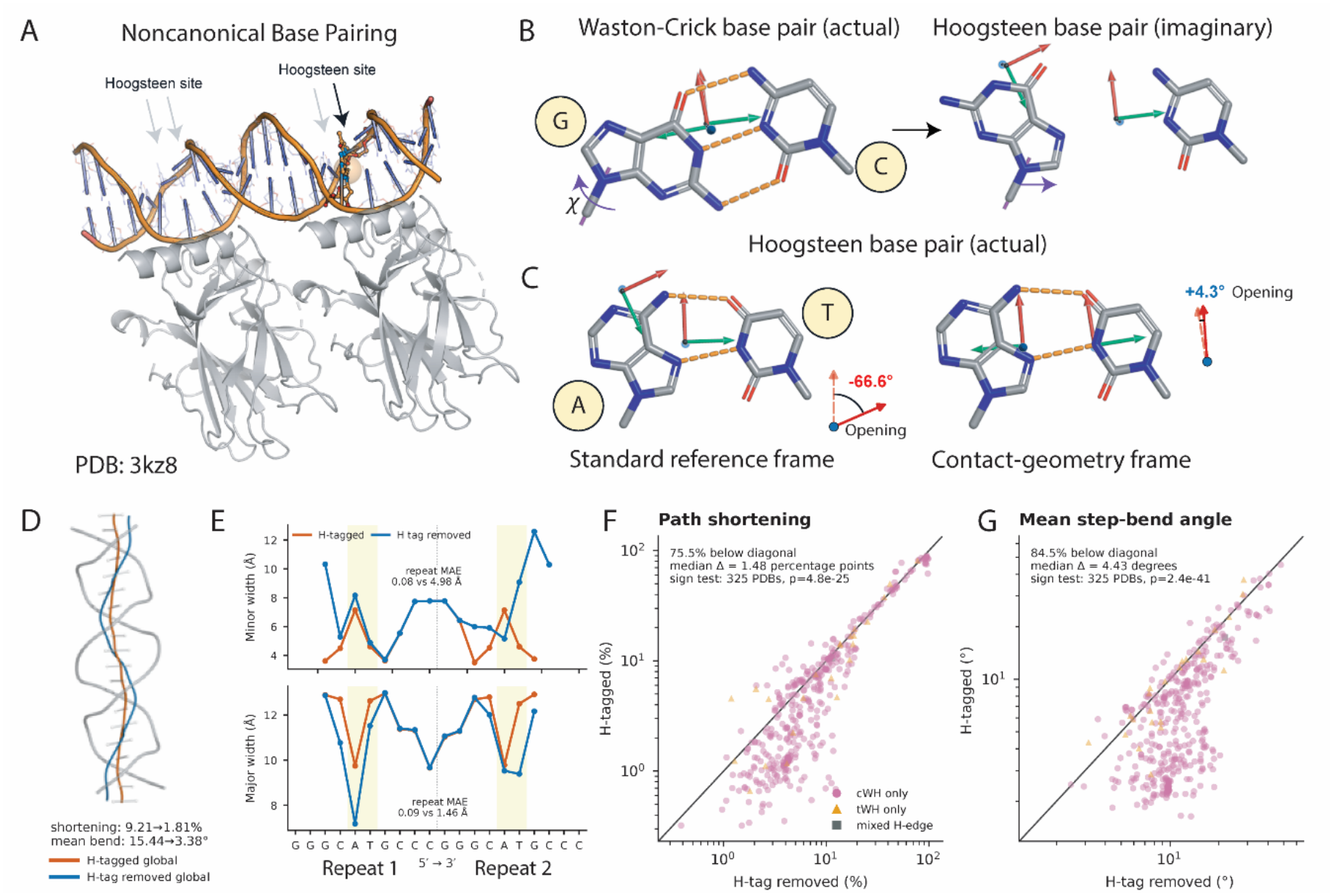
Contact-geometry frames propagate from noncanonical base-pair geometry to global DNA-shape descriptors. A. DNA-bound p53 complex with PDB ID 3KZ8. The co-crystal structure contains four p53 DNA-binding domains forming a tetramer. Only two p53 monomers bound to one helical face of a response element are shown for clarity, and the two central Hoogsteen base pairs of both half sites are highlighted. B. Standard-frame representation of an observed Watson–Crick G/C base pair and a schematic 180° rotation about the purine glycosidic bond used to illustrate Hoogsteen base pairing. C. Observed A/T Hoogsteen base pair at nucleotide level 5 in the complex PDB ID 3KZ8. Standard fitted frames report an Opening of −66.6°, whereas contact-geometry frames give 4.3°. D–G. Paired pyCurves analyses of identical coordinates and topology maps, performed with Hoogsteen (H)-edge annotations retained, thereby activating contact frames, or removed, thus retaining standard fitted frames. D. Optimized global helical axes for PDB ID 3KZ8 under the two frame assignments. E. Minor- and major-groove-width profiles across the two 10-bp half sites. Shaded intervals mark Hoogsteen base pair-containing nucleotide levels; annotations give the repeat-to-repeat mean absolute error for the contact-frame and standard-frame analyses. F,G. Paired comparisons of path shortening and mean interior step-bend across *n*=325 PDB entries. The diagonal denotes equality; points below the diagonal indicate a lower value when contact frames were used. Colors distinguish cWH-only, tWH-only, and mixed H-edge annotations. Insets report the fraction of observations below the diagonal, the median paired difference defined as standard-frame minus contact-frame value, and the exact one-sided sign-test result.

Because the selected base frames enter the axis optimization, changing the calculation frame can propagate from local base-pairing geometry to the inferred global helical path. In the 3KZ8 complex, retaining the Hoogsteen-edge tags repositioned the optimized helical axis relative to the tag-removed standard-frame control (Figure 3D) and substantially increased the agreement between the minor- and major-groove profiles of the two 10-base pair repeats (Figure 3E). Across 325 PDB entries containing at least one Hoogsteen-edge annotation, contact-frame analysis yielded lower inferred path shortening by 75.5% of paired comparisons, with a median change of −1.48 percentage points (sign test, *P* = 4.8 × 10^−25^). Mean interior base-pair-step bend was lower in 84.5% of comparisons, with a median change of −4.43° (*P* = 2.4 × 10^−41^; Figure 3F, G). Rotational intra-base-pair and step-parameter distributions for the broader noncanonical base-pair dataset are shown in Supplementary Figure S14.

### pyCurves enables efficient in-memory trajectory-scale DNA shape analysis

To assess the ability of pyCurves in MD simulation data analyses, HexABC data of microsecond-scale simulations of hundreds of DNA oligonucleotides were downloaded (24). We selected one MD simulation project (seq001-01) to test our global helical axis optimization application of calculating global and local shape. Since the global-axis optimization is iterative and potentially sensitive to initialization, whereas the local-axis smoothing is deterministic, we had to use repeated frame-by-frame calculation that is much slower. We used the ‘warm start’ option (see Materials and Methods) to speed up the optimization by using the preceding frame’s optimized helical axis as the initial helical axis for the next frame, since the helical axis moves minimally over very short time spans. The detailed protocol of the MD simulation can be found in (24). We processed the trajectory with a step size of 100, resulting in 5,000 frames. Intact frames are defined as the frames with all base pairs (including the terminal base pairs) satisfying the pyCurves coordinate-presence criteria. The ‘warm start’ option shows no difference to the results for intact frames using the regular initialization (Supplementary Figure S15).

The results show that the globally optimized helical axis is correlated with a locally smoothed axis but still differs (Figure 4A) and aligns with results for static conformations (Figure 2C). We selected 2,815 intact frames that follow a strict geometry threshold filtering (see Supplementary Materials and Methods). Using the curvature calculation method (33), we calculated the scaled step curvature for all base-pair steps except the terminal regions (terminal regions are considered in the helical axis optimization, even for time steps when they are frayed) (Figure 4B, 4C). In this trajectory, global optimization (Figure 4B) revealed a richer landscape of the curvature dynamics. We selected one illustrative divergent frame (frame 75,400) between the global and local axes to overlay the curvature differences (Figure 4D). With a globally optimized helical path, global shape can be once again calculated, revealing DNA shape parameters with the path movement bias removed (Figure 4E, 4F).

**Figure 4.**
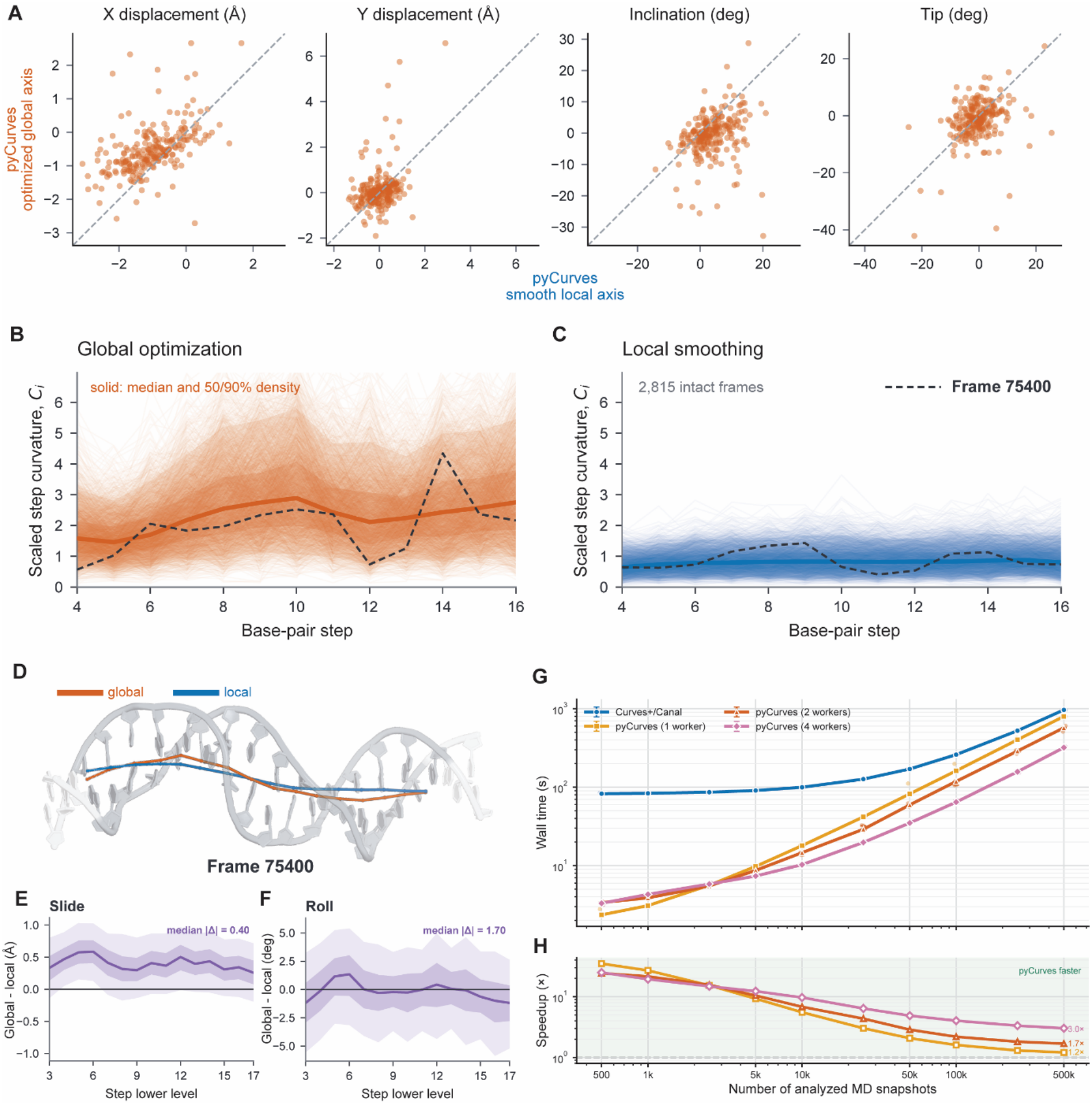
pyCurves in molecular dynamics (MD) simulation analyses. A. Four DNA axis shape features for 5,000 frames in the example MD simulation data. B. Calculated scaled step curvature (see Supplementary Materials and Methods) using global axis features. Larger values indicate a more pronounced curvature of the helix. Selected frame 75,400 (out of the raw 500,000 frames) shown as dashed black line. 2,815 structurally intact frames were classified using pyCurves-MD annotation (See Supplementary Materials and Methods). C. Calculated scaled step curvature (see Supplementary Materials and Methods) using local axis features. Larger values indicate more pronounced curvature of the helix. Selected frame 75,400 is shown as dashed black line. D. Overlay of the global and local helical axes in the structure snapshot of frame 75,400. E. DNA shape parameter difference of global and local Slide (ΔSlide). F. DNA shape parameter difference of global and local Roll (ΔRoll). G. End-to-end wall time for the Curves+/Canal workflow and pyCurves batch analysis using 1, 2, or 4 workers. The ten sampling densities contained 500–500,000 evenly spaced snapshots from the same 500,000-frame trajectory. Lines and symbols show the median of five independent MD runs, error bars show the interquartile range, and faint points show individual runs. H. Speedup calculated as the median Curves+/Canal wall time divided by the median pyCurves wall time for each sampling density and worker configuration. Values above 1 indicate that pyCurves completed the workflow faster.

Second, we demonstrate the computation speed of pyCurves. The regular repeated frame-by-frame calculation is rather slow for either local or global axis conventions. For a globally optimized helical axis, an iterative BFGS minimization must be performed for each frame. However, local axis smoothing is deterministic. We utilized batch vectorization and NUMBA (34) to pack calculations into matrix calculations or Just-In-Time (JIT) compiler instead of linear one-by-one interpreted computations. On one single machine of our high-performance clusters (Spec: AMD EPYC 7513 32-Core Processor and 256 GB RAM), we achieved a consistently better run time than the current Curves+/Canal combinations especially for coarser snapshot extraction as we opted to use modern Python trajectory handling packages (Figure 4G, 4H). If we opt to use multi-processing, performance can be further improved (Figure 4G, 4H). Another critical difference between pyCurves and Curves+/Canal is that pyCurves is a standalone single pipeline, while Curves+ relies on disk I/O to store files for the Canal script to process data. Depending on a user preference, all intermediate data can be stored and consumed in memory for immediate downstream analysis tasks.

## Discussion

pyCurves modernizes the Curves framework at the implementation, workflow, and analytical levels. At the implementation level, the Python reimplementation replaces hand-derived derivatives and legacy optimization code with maintainable scientific computing components, reducing barriers to further development. For example, in future updates, pyCurves can be expanded into applying global helical axis optimization for non-double stranded or distorted RNA strands. At the workflow level, automatic topology inference, direct PDB/mmCIF input, structured output, and visualization reduce manual preprocessing and improve interoperability. The present results establish three analytical contributions. First, pyCurves analyzed all DNA helical regions in the benchmark dataset and, for canonical structures supported by the legacy programs, reproduced Curves and Curves+ parameters within their reporting precision. Second, the contact-geometry reference frame provided an alternative description of noncanonical base pairs in which the interacting edges, rather than the Watson–Crick orientation of the parent bases, define the reported geometry. Third, pyCurves supported both global-axis optimization and high-throughput local-axis smoothing within a unified Python workflow. Together, these results establish pyCurves as both a compatible successor to the Curves lineage of tools and an extensible framework for contemporary structural and simulation trajectory analyses.

The distinction between global-axis optimization and local-axis smoothing is central to interpreting pyCurves output. The two constructions were positively correlated for several parameters but were not interchangeable in either static structures or MD trajectories. A globally optimized axis represents a coherent path determined jointly by multiple base-pair levels, whereas local smoothing constructs the axis from neighboring geometry using a deterministic procedure. Consequently, the two modes answer related but different structural questions. Local smoothing is appropriate when throughput and reproducibility are the primary requirements, while global optimization can retain information about overall curvature, kinks, and protein-induced deformation. The axis convention should therefore be treated as an analytical choice rather than as an implementation detail.

A second conceptual issue concerns the choice of reference frame for noncanonical base pairs. Standard base frames (22) are well suited for canonical Watson–Crick geometry, but large parameter values may arise when a base uses a different edge for base pairing or glycosidic orientation. In these cases, the reported rotation can reflect the coordinate convention as much as the physical deformation. By relocating the frame with respect to the interacting base edge, the contact-geometry representation separates these effects and provides parameters that are easier to interpret in the context of the observed interaction. Because the contact-frame origins lie on the interacting edges, the resulting Stretch values contain an offset related to the inter-edge separation and are therefore not directly comparable with the standard-frame Stretch. Importantly, the contact-geometry frame is an alternative coordinate system rather than a correction to the atomic structure. Values calculated using different frame conventions should not be combined without recording the selected mode and the corresponding LW annotation (28).

The two MD analysis modes expose a practical trade-off between global structural information and computational throughput. Warm-started frame-by-frame optimization retains the global Curves axis and is therefore suitable for examining collective axis dynamics in selected trajectories or conformational states. In contrast, the vectorized local-axis implementation enables rapid processing of large numbers of snapshots and avoids the intermediate-file workflow required by Curves+/Canal. A useful analysis strategy may therefore be the screening of long trajectories with the batched local mode and subsequently apply global optimization to selected regions or frames. Because the measured speedup depends on trajectory length, snapshot spacing, file handling, and hardware, performance should be interpreted under the benchmark conditions reported here rather than as a constant improvement under any circumstances.

pyCurves is intended to complement rather than replace the existing nucleic-acid structure analysis ecosystem. Curves and Curves+ (2, 3) remain foundational reference implementations for nucleic-acid helical analysis, while X3DNA/DSSR (17, 18) provide extensive structural annotation and reconstruction capabilities. The recently introduced MDNA method (35) integrates DNA model construction and manipulation with rigid-body analysis of structures and trajectories. pyCurves occupies a complementary space by emphasizing compatibility with the Curves lineage of tools, alternative helical-axis conventions, automated topology inference, contact-geometry analysis, and scalable trajectory processing. Its Python API and machine-readable outputs also make the calculations easier to incorporate into reproducible pipelines and downstream statistical or machine-learning analyses.

Several limitations define the present scope. Automatic topology inference currently applies a one-to-one pairing model between distinct traced strands in duplex mode and therefore does not cover all intrachain base pairs commonly seen in RNA structures. General-purpose annotation tools such as DSSR (18) provide broader coverage of intrachain and higher-order interactions and therefore complement the present scope of pyCurves. Modified residues are analyzed through parent-base mappings, which may not capture geometric effects introduced by every possible chemical modification. Contact-geometry parameters depend on reliable interacting-edge or LW assignments and require further validation against expert-curated noncanonical-base-pair benchmarks and consensus annotations. Finally, global-axis optimization remains computationally more expensive and potentially more sensitive to initialization than deterministic local smoothing. Future work should therefore expand topology inference, quantify assignment uncertainty, standardize noncanonical frames through curated evidence, and extend global-axis analysis to a broader range of nucleic-acid architectures especially for single-stranded RNA or DNA where the strand path is highly flexible.

Within these boundaries, pyCurves provides a viable foundation for continuing and extending Curves-style DNA shape analysis.

## Acknowledgements

This manuscript is dedicated to Heinz Sklenar (1939–2025; R.R.’s Ph.D. advisor) and Richard Lavery (1952–2026; R.R.’s postbac advisor) in recognition of conceiving the legacy Curves algorithm and in honor of their many lasting contributions to the field of nucleic acid structure analysis. The authors thank all members of the Rohs lab for helpful suggestions, comments, and software testing.

During the preparation of this manuscript, the authors used conversational AI tools, including OpenAI ChatGPT (versions Sol 5.6/6.1), to assist with language editing, readability, and text structuring. After using these tools, the authors thoroughly reviewed and edited all content and take full responsibility for the final published article.

## Supplementary data

Supplementary data is available for this study.

## Data Availability

The pyCurves source code is freely available on GitHub at https://www.github.com/JinsenLi/pyCurves/ under the BSD-3-Clause license. PDB IDs, analysis pipelines, and intermediate results are available on Figshare at https://doi.org/10.6084/m9.figshare.34557528.

