## Supplementary Data for "pyCurves: a modernized and expanded implementation of the Curves algorithm for DNA helical analysis"

*Correspondence should be addressed to: rohs@usc.edu


#### Supplementary Materials and Methods

##### S1. Nucleotide recognition and strand tracing

Residue names are mapped to A, C, G, T, or U using standard DNA/RNA aliases and a curated Nucleic Acid Knowledgebase-derived mapping for modified nucleotides. Supported special classes of nucleobases, including inosine, are retained explicitly. A residue is accepted as a nucleotide when it contains a C1′/C1* atom and at least three atoms associated with the mapped parent-base ring system. Known nucleotide-like HETATM residues that lack a glycosidic anchor or the minimum ring system atoms required for fitting are discarded. Unknown residues are not used for topology inference.

For accepted modified nucleotides, all topology and base-frame calculations use the mapped parent-base atom definitions. The original residue name is retained so that the chemical modification status remains distinct from the parent-base identity. Additional substituent atoms are ignored during parent-frame fitting, whereas missing template atoms, unused base atoms, and the fitting RMSD are recorded as quality metadata.

Residues are ordered by molecular subunit index. A new strand is initiated upon a change in chain identifier, a subunit-index discontinuity greater than four, a sugar-center separation greater than 12 Å, or a sugar-center separation greater than 8.5 Å for which an O3′–P bond cannot be resolved. Segments containing fewer than two nucleotides are excluded. Base pair searches are performed only between distinct traced strands in duplex-only mode; the present algorithm does not infer intrachain pairs within a single traced strand.

##### S2. Geometric representation and candidate-pair detection

For each nucleotide, the algorithm calculates the centroid of its base atoms, the centroid of its sugar atoms, and the centroid of a predefined set of potential hydrogen-bond and edge-contact atoms. A standard base frame is obtained by least-squares fitting the atoms shared by the residue and its parent-base template. At least three shared atoms are required.

For two fitted bases, the relative geometry is considered eligible when:

$$d_{\mathrm{origin}} \leq 15.0\ \text{Å}, \qquad d_{\perp} \leq 2.5\ \text{Å}, \qquad \alpha_{\mathrm{normal}} \leq 65^{\circ},$$

where $d_{\mathrm{origin}}$ is the distance between fitted reference origins, $d_{\perp}$ is the maximum displacement along either base normal, and $\alpha_{\mathrm{normal}}$ is the acute angle between the base normals. Base pairs failing these criteria are rejected unless they received a confident Leontis–Westhof (LW)-exemplar assignment.

Base pairs whose hydrogen-bond-atom centroids are separated by more than 11 Å are removed before detailed contact analysis. Remaining base pairs are tested for heavy-atom contacts using a 3.8 Å cutoff. Explicit patterns are evaluated for A–T/U and G–C Watson–Crick base pairs, G–U and supported inosine-containing wobble pairs, and A–T/U and G–C Hoogsteen-like pairs. A match to at least two contacts from one pattern was required.

If no explicit pattern is recovered, a generic search is performed over predefined base-edge atoms, including heteroatoms, selected C–H proxy atoms, and ribose O2′ atoms. Candidate contacts are ordered with non-carbon contacts first and then by distance. Contacts are selected greedily while preventing reuse of an atom on either base. At least two contacts are required for a generic noncanonical pair. A confident LW-exemplar assignment can support a pair for which only one heavy-atom contact is recoverable.

Unless supported by a confident LW assignment, candidate base pairs are required to have a base-centroid separation of no more than 9 Å. Generic noncanonical candidates are additionally required to have a maximum inter-base plane offset of no more than 3.2 Å.

Base pairs provided by _ndb_struct_na_base_pair records in an mmCIF file, or by an equivalent external source, are mapped to molecular subunits using chain and residue identifiers. These source pairs are included as high-priority topology anchors. Their published pair names and LW or Saenger designations are retained as reference annotations but are not treated as coordinate observations.

#### S3. Candidate ranking and one-to-one selection

Each candidate is assigned the score

$$S = P_f - 2N_{\mathrm{c}} + \bar{d} + 0.05d_{\mathrm{base}} + \max(0, \delta_{\perp} - 2),$$

where $N_{\mathrm{c}}$ is the number of matched contacts, $\bar{d}$ is their mean distance, $d_{\mathrm{base}}$ is the distance between base centroids, and $\delta_{\perp}$ is the interbase plane offset, with all distances expressed in Å. The family-priority term is

$$P_f = \begin{cases} -200, & \text{source-annotated pair,} \\ -120, & \text{Watson--Crick or wobble pattern,} \\ -90, & \text{Hoogsteen-like pattern,} \\ -80, & \text{LW-exemplar-supported pair,} \\ -50, & \text{generic noncanonical pair.} \end{cases}$$

Lower scores represent stronger candidates. This ordering prevents a generic interaction with several weak contacts from displacing a chemically recognized pair. Candidates are sorted by score separately for each pair of strands and selected greedily under a one-to-one constraint. Thus, once either nucleotide has been assigned, all lower-ranked candidates involving that nucleotide are discarded. At least two selected pairs are required to construct a duplex topology.

#### S4. Strand orientation and register construction

Selected pairs are ordered along a primary strand and used as register anchors. Parallel and antiparallel orientations are scored according to

$$R(d) = \sum_k \left[ 1 + \frac{|\Delta q_k - d\Delta p_k|}{\max(1, \Delta p_k)} \right]^{-1}, \qquad d \in \{-1, +1\},$$

Where $\Delta p_k$ and $\Delta q_k$ are the sequence-position changes between consecutive anchors on the two strands. The direction with the greater score is selected; antiparallel orientation is preferred in the event of a tie.

An isolated anchor is removed when omitting it restored an otherwise continuous register and the alternative register is geometrically supported. Weak generic noncanonical or noncomplementary terminal anchors are also removed when at least two plausible pairs support an alternative terminal register. Source-annotated anchors are not treated as weak terminal anchors.

The retained anchors are converted into aligned Curves levels. Residues occurring between consecutive anchors are aligned using base pairing geometry and stacking continuity. A recovered register base pair normally requires base-center and hydrogen-bond-center separations of no more than 7.8 and 6.2 Å, respectively. For a noncomplementary pair, support requires either two generic contacts, one recognized pattern contact, or a single generic contact under the tighter center-distance limits of 6.6 and 5.2 Å. Complementary pairs can also be recovered from a relaxed recognized contact using a 4.1 Å cutoff.

Bracketed mismatches are accepted only when the base- and contact-center separations are no more than 7.0 and 6.2 Å, at least one short contact is present, and the pair is consistent with the local stacking register. Unmatched residues are represented by zero entries in the opposing topology row. The same register plausibility test is used to extend the paired region at either terminus.

#### S5. Leontis–Westhof classification

Each fitted standard base frame is converted to the corresponding Find RNA 3D (FR3D) convention. For the directed pair $1 \rightarrow 2$, the geometric descriptor is

$$\mathbf{g}_{12} = (x, y, z, n, \theta),$$

where $x, y, z$ describe the position of the second glycosidic atom in the first base frame, $n$ is the relative base-normal alignment, and $\theta$ is the in-plane relative rotation. Descriptors are calculated in both residue orders to preserve the directionality of asymmetric LW families.

The descriptors are compared with bundled FR3D-derived envelopes covering the 18 directed families, with W (Watson–Crick), H (Hoogsteen), S (Sugar), c (cis), and t (trans),

$$\{c, t\} \times \{W, H, S\} \times \{W, H, S\}.$$

A family is eligible only when its radial, $x$, $y$, $z$, normal-alignment, and angular limits are all satisfied. For each eligible family, a normalized distance from the envelope center is calculated as the root-mean-square of the five normalized descriptor deviations. The lowest-scoring family is considered confident when its center score is no greater than 0.95 and when its score is separated from the next-best family by at least 0.10. Descriptors outside every envelope remain unclassified.

When no confident exemplar assignment is obtained, a cWW pose can be recognized from the fitted standard frames when the general pair-eligibility criteria are satisfied and

$$\mathbf{x}_1 \cdot \mathbf{x}_2 \geq 0.85, \qquad \mathbf{y}_1 \cdot \mathbf{y}_2 \leq -0.85, \qquad \mathbf{z}_1 \cdot \mathbf{z}_2 \leq -0.85.$$

Otherwise, the interacting W, H, or S edge of each base is estimated from its contact atoms. Contacts unique to one edge receive additional weight, and ties are resolved in W, H, S order. Cis/trans orientation is determined from the positions of the glycosidic bonds relative to the contact axis and the mean base-pair normal. Contact-only assignments are promoted to definitive topology markers only for supported tWW or chemically recognized Hoogsteen-like cases; ambiguous generic edge votes remain diagnostic.

#### S6. Base pair identity, presence, and annotation provenance

Base pair identity is assigned from the parent bases. A–T/U and G–C are treated as canonical Watson–Crick identities. G–T/U and the supported inosine pairs are treated as recognized wobble identities, while other combinations are classified as mismatches. Identity alone does not establish base pairing geometry: for example, a wobble identity is assigned definitively only when compatible cWW geometry is observed.

A coordinate pair is reported as present when its fitted geometry is eligible, at least one short contact is recovered, and either a confident LW assignment or at least two contacts support the interaction. A pair with only eligible fitted geometry or a single unsupported contact is reported as uncertain; a pair lacking both types of evidence is reported as absent.

Observed and reference LW families are stored separately. Explicit input or source annotations define the reference geometry and can control the calculation frame, whereas the observed LW family describes only the supplied coordinates. Classic purine-Hoogsteen/pyrimidine-Watson–Crick edge combinations are reported as Hoogsteen when in cis and reverse Hoogsteen when in trans conformation. For G–C Hoogsteen assignments, the protonation state of cytosine is marked as unresolved. Other confident LW families are reported as noncanonical ‘other’ geometries without changing the underlying mismatch or parent-base identity.

#### S7. Selection of the calculation-frame mode

Base pair identity, observed geometry, reference geometry, and calculation-frame selection are stored separately. A pair is noncanonical by identity when its parent bases are not A–T/U or G–C, and noncanonical by geometry when its Leontis–Westhof (LW) family differs from cWW. Noncanonical identity alone does not activate an alternative calculation frame. For example, a mismatch assigned to cWW geometry retains the fitted standard base frames.

Reference pair geometry is encoded in the topology using a directed three-character tag,

$$gE_1E_2,$$

where $g \in \{c, t\}$ specifies cis or trans glycosidic orientation and $E_1, E_2 \in \{W, H, S\}$ identify the interacting edges in topology order. An explicit cWW tag retains the fitted standard frames. Every other explicit LW family, including tWW, activates contact-geometry frame construction. Thus, tWW differs from cWW not because it uses different interacting edges, but because the trans glycosidic relationship requires a different directed pair-frame representation.

An [unresolved] marker allows the calculation mode to be determined from the supplied coordinates. A confident observed non-cWW assignment activates the corresponding contact-geometry frames. If an LW family cannot be assigned but one or more stable inter-base contacts are recovered, pyCurves can construct a provisional atom-contact frame without assigning W, H, or S edges. Otherwise, the fitted standard frames are retained. Coordinate-only or source annotations remain descriptive and do not silently change the calculation frame unless they are promoted to reference geometry in the topology.

#### S8. Construction of contact-geometry frames

For each member $k \in \{1,2\}$ of a non-cWW pair, let $\mathcal{P}_k$ denote the coordinates of the atoms defining its annotated interacting edge. Atoms recovered as interbase contacts are used first. If fewer than two such atoms are available, the set is supplemented with other available atoms assigned to the same W, H, or S edge. A contact frame is constructed only when at least two edge atoms are available for each base.

The interaction-frame origin is the centroid of the edge atoms,

$$\mathbf{o}_k^{\text{int}} = \frac{1}{|\mathcal{P}_k|} \sum_{\mathbf{p} \in \mathcal{P}_k} \mathbf{p}.$$

The fitted base normal is retained:

$$\mathbf{e}_{z,k}^{\text{int}} = \mathbf{e}_{z,k}^{\text{fit}}.$$

The edge coordinates are centered and projected into the base plane,

$$\widetilde{\mathbf{p}} = \left( \mathbf{I} - \mathbf{e}_{z,k}^{\text{int}} {\mathbf{e}_{z,k}^{\text{int}}}^T \right) \left( \mathbf{p} - \mathbf{o}_k^{\text{int}} \right).$$

The first principal direction of the projected edge coordinates defines the interaction-frame $x$ axis. Its initial sign is chosen to maximize its alignment with the fitted $x$ axis. The remaining axis is constructed as

$$\mathbf{e}_{y,k}^{\text{int}} = \mathbf{e}_{z,k}^{\text{int}} \times \mathbf{e}_{x,k}^{\text{int}},$$

followed by orthonormalization.

A common inter-base contact direction is calculated from the mean vector joining the matched contact atoms on base 1 to those on base 2. If explicit matched contacts are unavailable, the vector between the two edge centroids is used. The $x$ and $y$ axes are reversed together when necessary so that $\mathbf{e}_{y}^{\text{int}}$ points along this common contact direction. Reversing both axes preserves the handedness of the frame.

The two interaction frames are constructed independently. They are not replaced by a shared averaged frame; consequently, relative buckle, propeller, and opening remain measurable.

#### S9. LW orientation and partner-frame alignment

Contact-frame construction and LW partner orientation are applied as separate operations. The local relationship between the two members is inferred from the complete directed LW family. In the implemented convention, a cis family is locally parallel when exactly one interacting edge is Hoogsteen and antiparallel otherwise; a trans family uses the opposite relationship. For an antiparallel relationship, the partner frame is transformed as

$$\mathbf{E}_2' = \mathbf{D}_{yz}\mathbf{E}_2, \qquad \mathbf{D}_{yz} = \text{diag}(1,-1,-1),$$

which reverses the partner $y$ and $z$ axes while preserving a right-handed frame. A parallel relationship retains the partner orientation before resolving the remaining in-plane sign ambiguity. The interacting edge defines an axis line rather than a directed vector. After applying the LW relationship, pyCurves therefore compares the two determinant-preserving in-plane alternatives

$$\mathbf{E}_2' \quad \text{and} \quad \mathbf{D}_{xy}\mathbf{E}_2', \qquad \mathbf{D}_{xy} = \text{diag}(-1,-1,1),$$

and retains the alternative with the smaller relative rotation to the first member frame. This operation preserves the fitted base normal. Canonical cWW pairs enter this procedure with fitted standard frames, whereas all other explicitly tagged LW families, including tWW, enter with member-specific contact-geometry frames.

#### S10. Normal orientation and frame continuity

The sign of a fitted base normal is not determined by the base plane alone. For contact-geometry pairs, pyCurves resolves this ambiguity over each contiguous run of eligible base-pair levels. At every level, the normals of the two members are first placed on a common unsigned line. The two possible signs are then evaluated using a binary dynamic program. The score favors alignment with the forward coordinate tangent of the base-pair centers and continuity with the selected normal at the preceding level. Standard-frame levels immediately adjacent to the run are used as fixed boundary anchors when available. The tangent contribution is assigned twice the weight of the continuity contribution. If the opposite normal branch is selected, both member frames are transformed by

$$\mathbf{D}_{xz} = \text{diag}(-1,1,-1).$$

Applying the same proper rotation to both members preserves the handedness and their relative pair geometry. Missing levels and explicit topology breaks divide the calculation into independent runs. A separate continuity operation generates the frames supplied to the global-axis optimizer. At each contact-geometry level, pyCurves considers the four proper sign-equivalent representations

$$\mathbf{D} \in \{\text{diag}(1,1,1), \text{diag}(1,-1,-1), \text{diag}(-1,1,-1), \text{diag}(-1,-1,1)\}.$$

The alternative with the greatest total alignment to the nearest unmodified fitted frame on either side is selected. Canonical fitted frames remain fixed anchors, preventing the sign selected at one noncanonical level from propagating through the remainder of the strand.

Finally, when consecutive base-pair frames are used for step-parameter calculation, an equivalent representation of the upper frame can be selected to minimize the apparent relative rotation. Ties were resolved in favor of forward Rise. This step-level branch selection is distinct from both the pair-normal orientation and the global-axis reference-frame adjustment.

The Curves+ reverse-$z$ rule is applied after frame construction. When

$$\left(\mathbf{o}_{i+1}^{\mathrm{bp}} - \mathbf{o}_{i}^{\mathrm{bp}}\right) \cdot \mathbf{e}_{z,i+1}^{\mathrm{bp}} < 0,$$

Rise and Twist are placed on the forward-$z$ branch by reversing their signs. The corresponding intra-pair correction changes the signs of Shear and Buckle only. Shift, Slide, Tilt, Roll, Stretch, Stagger, Propeller, and Opening remain unchanged.

#### S11. Additional details of global-axis optimization

The global-axis objective defined in the main text is evaluated in 64-bit arithmetic using JAX automatic differentiation and minimized with the BFGS implementation in SciPy. X and Y displacement are internally scaled by 0.5, whereas Inclination and Tip are converted to radians and scaled by 1.5. The default gradient-convergence tolerance is $10^{-6}$, and the default maximum number of iterations is 500. Input helical variables are used as initial values when supplied; otherwise, they are initialized to zero.

In combined-strand analyses, the point initially constructed from the active member frame is translated along the axis direction to the mean longitudinal projection of all occupied member-frame origins. This translation does not change the represented axis line. Missing levels are assigned provisional points 3.4 Å along the preceding direction for array continuity, but adjacent steps do not contribute to the objective.

#### S12. Local curvilinear helical axis smoothing

The local-axis mode follows the Curves+ axis/smooth construction and requires the standard reference-frame convention. A mean base-pair frame is first constructed at each paired level from the geodesic rotational midpoint of the two oriented member frames and the arithmetic midpoint of their origins. When only one member is present, its frame supplies the level frame. Contact-geometry levels use the corresponding sign-resolved interaction frames before construction of the mean frame.

For every pair of consecutive frames on one strand, pyCurves calculates the screw axis of the relative rigid-body transformation. Let $\boldsymbol{\omega}$ be its rotation vector, $\theta = \|\boldsymbol{\omega}\|$, $\mathbf{a} = \boldsymbol{\omega}/\theta$, and $\Delta\mathbf{o} = \mathbf{o}_{i+1} - \mathbf{o}_i$. For a nonzero rotation, a point on the screw axis is calculated as

$$\mathbf{p} = \frac{\mathbf{o}_i + \mathbf{o}_{i+1}}{2} + \frac{\mathbf{a} \times [\Delta\mathbf{o} - (\mathbf{a} \cdot \Delta\mathbf{o})\mathbf{a}]}{2\tan(\theta/2)}.$$

For a near-zero rotation, the translation direction and midpoint of the two origins are used. At each of the two participating levels, $\mathbf{p}$ is translated along the screw axis to the point closest to the mean base-pair origin. Axes and projected points contribute to both adjacent levels and, when available, from both strands.

The preliminary axes and points at each level are averaged and then smoothed over a window extending four levels in either direction. An offset $k \in [-4,4]$ received weight

$$w_k = 1 - \frac{k^2}{25}.$$

Before averaging, the source axis point is projected along its own axis onto the plane associated with the target base-pair origin. The weighted axis sum is normalized, and the final point is translated along the resulting direction to the point closest to the target origin. Levels separated by a zero-support level are not smoothed across that discontinuity. Unlike the global Curves axis, this construction is deterministic and does not minimize a whole-structure objective.

#### S13. Convention-specific rigid-body calculations

The midpoint decomposition defined in the main text is applied after strand orientation, LW partner orientation, and frame-continuity resolution. Standard cWW pairs uses fitted standard frames, whereas explicitly tagged non-cWW pairs use the corresponding interaction frames. Because the $+y$ axis of an interaction frame is directed toward its partner, contact-frame intra-pair rotations use the primary-to-partner ordering; standard fitted frames retain the Curves+/Tsukuba partner-to-primary ordering.

The legacy convention retains the original Curves 5.3 formulas for canonical base pairs and steps. Calculations involving contact-geometry or other noncanonical frame branches use the standard midpoint decomposition. The reverse-$z$, equivalent-frame, and missing-level rules are described in S10.

#### S14. Axis path length, shortening, and bending summaries

For an analyzed axis extending from level $a$ to level $b$, the discrete path length is

$$L = \sum_{i=a+1}^{b} \|\mathbf{h}_i - \mathbf{h}_{i-1}\|,$$

and the end-to-end distance is

$$D = \|\mathbf{h}_b - \mathbf{h}_a\|.$$

Axis shortening is reported as a percentage,

$$S = 100\left(1 - \frac{D}{L}\right).$$

Two terminal bend measures reproduce the legacy Curves summaries. The direction-based bend is the angle between the axis directions at the two endpoints,

$$\Theta_{\mathrm{UU}} = \cos^{-1}(\mathbf{u}_a \cdot \mathbf{u}_b).$$

The path-based terminal bend is the angle between the first and last axis segments,

$$\Theta_{\mathrm{PP}} = \cos^{-1}\left[(\widehat{\mathbf{h}_{a+1} - \mathbf{h}_a}) \cdot (\widehat{\mathbf{h}_b - \mathbf{h}_{b-1}})\right].$$

For each interior level, pyCurves additionally calculates the displacement of the axis from the end-to-end chord and a signed bending direction in the local axis frame. Define

$$\mathbf{e} = \frac{\mathbf{h}_b - \mathbf{h}_a}{\|\mathbf{h}_b - \mathbf{h}_a\|}, \qquad \mathbf{t}_i = \mathbf{h}_i - \mathbf{h}_a.$$

The perpendicular offset from the end-to-end chord is

$$O_i = \|\mathbf{t}_i - \mathbf{e}(\mathbf{e} \cdot \mathbf{t}_i)\|.$$

Let $\mathbf{u}_i$ be the local axis direction and $\mathbf{v}_i$ its local transverse $x$-direction. The vector used to define the signed bending direction is

$$\mathbf{c}_i = \mathbf{e}\frac{\mathbf{u}_i \cdot \mathbf{t}_i}{\mathbf{u}_i \cdot \mathbf{e}} - \mathbf{t}_i.$$

The reported interior bending direction is

$$B_i = s_i \cos^{-1}\left(\frac{\mathbf{c}_i \cdot \mathbf{v}_i}{\|\mathbf{c}_i\|}\right),$$

where $s_i = -1$ when

$$\mathbf{u}_i \cdot (\mathbf{v}_i \times \mathbf{c}_i) < 0$$

and $s_i = +1$ otherwise. Only finite interior values, excluding the two terminal summary rows, are included when a mean interior bend is calculated.

#### S15. Backbone torsions and sugar pseudorotation

Backbone atoms are traced through the molecular connectivity graph rather than by residue numbering alone. Explicit covalent bonds from the coordinate file are retained when available; otherwise, standard sugar-phosphate connectivity is used to identify neighboring atoms. For nucleotide $i$, the reported backbone torsions are

$$
\begin{aligned}
\alpha_i &: \mathrm{O3'}_{i-1} - \mathrm{P}_i - \mathrm{O5'}_i - \mathrm{C5'}_i, \\
\beta_i &: \mathrm{P}_i - \mathrm{O5'}_i - \mathrm{C5'}_i - \mathrm{C4'}_i, \\
\gamma_i &: \mathrm{O5'}_i - \mathrm{C5'}_i - \mathrm{C4'}_i - \mathrm{C3'}_i, \\
\delta_i &: \mathrm{C5'}_i - \mathrm{C4'}_i - \mathrm{C3'}_i - \mathrm{O3'}_i, \\
\epsilon_i &: \mathrm{C4'}_i - \mathrm{C3'}_i - \mathrm{O3'}_i - \mathrm{P}_{i+1}, \\
\zeta_i &: \mathrm{C3'}_i - \mathrm{O3'}_i - \mathrm{P}_{i+1} - \mathrm{O5'}_{i+1}.
\end{aligned}
$$

The glycosidic torsion is calculated as C4–N9–C1′–O4′ for purines and C2–N1–C1′–O4′ for pyrimidines. Prime and star atom-name variants are treated as aliases.

The five endocyclic sugar torsions are denoted $\nu_0, \ldots, \nu_4$, beginning with O4′–C1′–C2′–C3′ and proceeding cyclically around the ring. The implementation uses the cyclic ordering

$$
\mathbf{v} = (\nu_1, \nu_2, \nu_3, \nu_4, \nu_0)
$$

and calculates

$$
a = \frac{2}{5} \sum_{\ell=0}^{4} v_\ell \cos(144^\circ \ell), \qquad b = -\frac{2}{5} \sum_{\ell=0}^{4} v_\ell \sin(144^\circ \ell).
$$

The pseudorotation amplitude and phase are

$$
\tau_m = \sqrt{a^2 + b^2}, \qquad P = \mathrm{atan2}(b, a) \ \mathrm{mod}\, 360^\circ.
$$

Puckers are assigned in consecutive $36^\circ$ phase intervals. When one or more required atoms are absent, the affected parameters are reported as missing rather than inferred across a covalent discontinuity.

#### S16. Curves groove geometry

Groove parameters are calculated only for combined analyses containing exactly two strands and at least four occupied base-pair levels. A continuous backbone trace is constructed for each strand from one selected atom per nucleotide. The default selector was *P*, with an effective radius of 2.9 Å. Consecutive backbone atoms are joined by cubic Hermite segments and sampled at 20 positions per nucleotide interval. Missing internal backbone points are linearly interpolated from neighboring valid points; a missing terminal point inherits the nearest available coordinate.

The helical axis is independently interpolated between consecutive axis levels using cubic segments constrained by the axis directions at their endpoints. The number of evaluated sublevels in an interval is

$$
n_i = \max\left[1,\, \mathrm{round}\left(\frac{|\mathrm{Rise}_i|(n_{\mathrm{level}} + 1)}{3.4}\right)\right],
$$

where $n_{\mathrm{level}} = 3$ by default. At every axis level or sublevel, a local frame is defined by the axis direction $\mathbf{u}$, a transported dyad direction $\mathbf{d}$, and

$$
\mathbf{t} = \mathbf{u} \times \mathbf{d}.
$$

The dyad at an integer level is obtained by projecting the sum of the two fitted base $x$ axes perpendicular to $\mathbf{u}$. Dyads at intermediate positions are transported and interpolated between adjacent levels.

The two signed sides of the dyad direction define the minor- and major-groove search regions. Within each region, the scanner searches the two backbone splines for opposing points satisfying the local crossing geometry and retains a local minimum of the inter-spline distance. The two selected points are not constrained to have the same longitudinal coordinate on their respective traces. If a discrete minimum is not recovered, an interpolated minimum can be used.

For groove $g$, let $\mathbf{p}_{1,g}$ and $\mathbf{p}_{2,g}$ be the selected spline points. The reported van der Waals-corrected width is

$$W_g = \left\| \mathbf{p}_{1,g} - \mathbf{p}_{2,g} \right\| - 2r_{\mathrm{vdW}}.$$

Thus, for the default P trace,

$$W_g = \left\| \mathbf{p}_{1,g} - \mathbf{p}_{2,g} \right\| - 5.8\ \text{Å}.$$

Groove depth is evaluated from the same crossing. With $\mathbf{c}$ denoting the local axis point, define

$$\begin{gathered}
h_k = \sqrt{\left\| \mathbf{p}_{k,g} - \mathbf{c} \right\|^2 - \left[ \left( \mathbf{p}_{k,g} - \mathbf{c} \right) \cdot \mathbf{d} \right]^2}, \\
\lambda = \frac{h_1}{h_1 + h_2}, \qquad \mathbf{m}_g = (1 - \lambda)\mathbf{p}_{1,g} + \lambda \mathbf{p}_{2,g},
\end{gathered}$$

and

$$\mu_g = \left( \mathbf{m}_g - \mathbf{c} \right) \cdot \mathbf{d}.$$

The legacy Curves depth references are $x_d - 3.0$ Å for the minor groove and $x_d + 4.0$ Å for the major groove, where $x_d$ is the local X displacement with its sign adjusted when the Tip branch is reversed. The reported depths are therefore

$$\begin{gathered}
D_{\mathrm{minor}} = \left( x_d - 3.0\ \text{Å} \right) - m_{\mathrm{minor}}, \\
D_{\mathrm{major}} = m_{\mathrm{major}} - \left( x_d + 4.0\ \text{Å} \right).
\end{gathered}$$

At sublevels, the depth reference is interpolated between the neighboring integer levels. The groove angle is the signed angle between the normal of the plane defined by $\mathbf{p}_{1,g} - \mathbf{c}$ and $\mathbf{d}$, and the local transverse direction $\mathbf{t}$; it is reported as the nearest integer degree. The helix diameter is estimated from the radial positions at which the two backbone traces cross the local axial plane.

Values depending only on an endpoint of either backbone spline are discarded. Unresolved crossings are reported as missing.

#### S17. Optional axis-support weighting

Axis-support weighting is disabled by default and does not alter the input topology, pair annotation, fitted local parameters, or backbone parameters. When enabled, it reduces the influence of a paired level on axis construction when the fitted standard-frame origins of the two bases become widely separated. This option will reduce the weight of some axis points when they are heavily deformed and might stabilize MD simulation analyses.

For an origin separation $d$, the support weight is

$$w(d) = \begin{cases} 1, & d \leq 4\ \text{Å}, \\ q^2(3 - 2q), & 4 < d < 8\ \text{Å}, \\ 0, & d \geq 8\ \text{Å}, \end{cases} \qquad q = \frac{8 - d}{4}.$$

For the global optimizer, each step term is multiplied by the smaller support weight of its two endpoint levels. For the local-axis construction, the same weights are applied when averaging the strand screw axes and when smoothing across neighboring levels. Smoothing is not allowed across a zero-support level. Axis-dependent output rows retain the applied support weight, and geometrically unsupported base-pair–axis values are reported as missing. This option changes the contribution of a requested pair to the helical axis but does not remove that pair or assigns a new pairing family. All analyses reported here did not use this option.

#### S18. Molecular-dynamics trajectory analysis

pyCurves provides a general frame-by-frame trajectory engine and a restricted vectorized batch engine. A reference molecular topology and Curves level map are constructed once. For every selected trajectory frame, the coordinate array is copied into this fixed molecular representation before base fitting and parameter calculation. Trajectories are read preferentially with MDAnalysis, with MDTraj used as a fallback; MDTraj coordinates are converted from nanometers to Å. Multi-model PDB files can also be processed without a separate trajectory file.

The frame-by-frame engine executes the complete static workflow, and therefore, supports global-axis minimization, contact-geometry frames, non-combined analyses, terminal virtual levels, backbone parameters, and groove calculations. In reference-topology mode, the same pair map and calculation-frame annotations were used for all frames. An optional annotation mode reruns coordinate-only pair detection after each frame calculation, allowing missing reference pairs and newly formed transient pairs to be reported without changing the parameter-calculation topology.

For warm-started global optimization, the optimized X displacement, Y displacement, Inclination, and Tip arrays from frame $t$ are used as the initial values for frame $t + 1$. Warm starting, therefore, alters only the numerical initialization and does not constrain the final axis. To prevent sign changes from producing discontinuous trajectories, the strand-axis direction signs selected for the first processed frame are retained for subsequent frames. Because warm starting and sign continuity depend on frame order, both operations are disabled when independent frames are processed by multiple worker processes.

The batch engine requires exactly two combined strands, standard base fitting, the local Curves+ axis convention, and no terminal virtual levels or explicit pair-geometry markers. Base fitting, midpoint-frame construction, local-axis smoothing, rigid-body parameters, backbone torsions, and groove preparation are vectorized over multiple frames. The groove-window search is then applied to each frame, using Numba acceleration when available. Independent coordinate batches can be distributed among worker processes while trajectory reading and output ordering remain in the parent process.

Summary statistics are accumulated without retaining every frame. Linear quantities used mergeable Chan–Welford means and variances. Angular quantities use circular means and the circular standard deviation

$$\sigma_\theta = \sqrt{-2 \ln R},$$

where $R$ is the mean resultant length; the final value is reported in degrees. Sugar-pucker, BI/BII, and $\alpha/\gamma$ conformational populations are accumulated as categorical counts and fractions.

#### S19. Parsing and quality control of Curves and Curves+ .lis files

Curves and Curves+ .lis files were parsed using a custom Python workflow. Before numerical extraction, each file was subjected to an output-level completeness check. Reports are considered valid only when they are present, non-empty, contain no recognized fatal diagnostic, and include the expected program and completed strand-analysis headers (CURVES 5.3 and Strand= for Curves; CURVES+ Version and Strands = for Curves+). Files associated with a timeout, non-zero executable return code, fatal message, missing output, or incomplete header were classified as failed and were not included in numerical comparisons. Importantly, the absence of an individual table or parameter does not automatically classify the complete run as failed: such cases were recorded as parameter-level missing data, allowing unaffected tables from the same analysis to remain available.

The parser identifies tables from their program-specific section headings. For Curves, the extracted sections comprise global base–axis parameters, global base-pair–axis parameters, global intra-base-pair parameters, global and local inter-base and inter-base-pair parameters, axis curvature, backbone and sugar parameters, and the full groove profile. For Curves+, the parsed sections are BP-axis, intra-BP, inter-BP, backbone, and groove parameters. The extracted quantities include intra-base-pair parameters (shear, stretch, stagger, buckle, propeller, and opening), inter-base-pair parameters (shift, slide, rise, tilt, roll, and twist), base-pair–axis parameters (x displacement, y displacement, inclination, and tip), backbone torsions ($\alpha$, $\beta$, $\gamma$, $\delta$, $\varepsilon$, $\zeta$, and $\chi$), sugar pseudorotation phase and amplitude, groove dimensions, and the axis-curvature quantities available from Curves. Helical-axis parameters were stored and analyzed separately from the other global parameters. In reports containing more than two strands or multiple strand-pair sections, values were extracted only from the requested comparison between strand 1 and the designated partner strand, which is strand 2 in the present analysis.

Numerical rows were associated with their physical strand and topology level rather than with a compact sequential row number. This retained explicit gap positions and prevented residues from different strands from receiving identical position identifiers. Differences in the step-numbering conventions of the different analysis programs were corrected during parsing: Curves inter-base and inter-base-pair step rows are shifted by one level so that Curves row 2 and Curves+ row 1 both represented the step beginning at topology level 1. Curves+ and pyCurves also associate $\alpha$ and $\beta$ with the nucleotide carrying the corresponding phosphate, whereas legacy Curves associates these torsion angles with the preceding nucleotide in the physical 5′–3′ direction.

Groove tables were parsed using their fixed-column layouts because whitespace tokenization can shift columns when residue identifiers fill their Fortran fields or when interpolation markers are appended to numerical values. For Curves, both the base-pair level and interpolated sub-level were retained, producing a full groove profile; rows with sub-level zero are additionally identified as base-pair-centered measurements. Asterisks marking interpolated values were removed without discarding the underlying numerical value. Curves groove data were excluded when the requested level exceeded 40, the sub-level exceeded 30, or the table contains more than 900 axis points, because these cases exceed the fixed array dimensions of the legacy groove.f implementation and may produce silently corrupted values. Curves+ reports only the integer-level W12, D12, W21, and D21 groove columns; these values were therefore compared at base-pair centers only. Curves+ groove tables from analyses involving more than two strands, or a partner other than strand 2, were excluded when their column-to-duplex mapping was ambiguous. These exclusions affect only groove measurements and do not invalidate other parameter groups from the same analysis. Both standard decimal and Fortran D-exponent representations were accepted. Non-finite values, blank fields, dash placeholders, and numerical missing-value sentinels such as 999 were treated as unavailable and omitted individually, without imputation.

Analyzed sequences were independently reconstructed from the .lis strand headers and continuation lines, preserving topology-level gaps. The number of printed non-gap bases was required to equal the strand length declared in the report, and strand numbering was required to be contiguous. Parsed Curves sequences were compared with the corresponding legacy-frame pyCurves sequences, whereas Curves+ sequences are compared with the corresponding Tsukuba-frame pyCurves sequences. Exact agreement was required at unmodified positions; alternative fitted-base symbols were permitted only at positions explicitly marked as modified by pyCurves, and gaps were never treated as wildcards. Only parameter values from sequence-consistent program pairs were subsequently aligned and written to the combined analysis tables. Parameter coverage and deliberately excluded tables were recorded separately so that program failure, report incompleteness, unsupported table layouts, and isolated missing parameter values remain distinguishable throughout downstream analysis.

#### S20. Generation of parameter-comparison scatter plots

Comparison plots were generated from all valid, position-matched parameter pairs. For visualization, at most 20,000 observations per panel were selected by reproducible reservoir sampling, whereas all observations were retained for the reported statistics. Panels display the central 98% of the combined values from both programs ($1^{st}$–$99^{th}$ percentiles, with 6% padding); clipped observations were counted on the panel but were not excluded from MAE, concordance correlation coefficient (CCC), or tolerance calculations. Panels containing more than 2,500 displayed observations used a 38 × 38 hexagonal-bin representation colored by the logarithmic number of observations per bin; smaller datasets were shown as semi-transparent points. Identical *x*- and *y*-axis limits and aspect ratios were used, with a solid identity line $y = x$ and a dashed ordinary least-squares fit calculated from the displayed central data. ’Within tolerance‘ was defined as the fraction of valid pairs for which the absolute inter-program difference did not exceed the expected rounding uncertainty: 0.005 Å for parameters reported to two decimal places and 0.05° for angular parameters reported to one decimal place. The corresponding thresholds were 0.05 Å for one-decimal groove distances and 0.5° for integer-valued groove angles. A small numerical guard was applied internally when testing the threshold (0.001 Å and 0.01°). This guard prevents boundary cases and floating-point representation (e.g., 0.0500000001) from being classified as disagreement. Angular differences were calculated as the signed shortest distance on a 360° circle.

#### S21. Noncanonical-pair cohort and parameter distributions

Base-pair levels in the retained PDB dataset were grouped independently by parent-base identity and observed LW geometry. A–T/T–A and G–C/C–G identities were classified as canonical identities; all other combinations were classified as noncanonical identities. Base pairing geometry was classified as cWW, non-cWW, or unresolved from the coordinate-derived LW assignment. Consequently, a canonical-identity pair adopting non-cWW geometry and a mismatch adopting cWW geometry remained distinguishable.

For the parameter-distribution analysis, every level carrying an explicit non-cWW calculation tag was evaluated with pyCurves contact-geometry frames and compared with the corresponding Curves+ result calculated from standard fitted frames. Intra-base-pair parameters were taken at the tagged level. Inter-base-pair parameters were collected from the steps immediately preceding and following that level when the required neighboring pair frames were available. Histograms were normalized independently to unit area. Display limits were defined from the combined $1^{st}$–$99^{th}$ percentile interval of the compared distributions; observations outside this interval were retained in the numerical summaries but not displayed. Dashed vertical lines marked the distribution medians.

#### S22. Effect of contact frames on axis and groove geometry

The effect of the calculation frame on global geometry was evaluated by rerunning each selected topology twice with identical coordinates and level maps. The tagged analysis retained the reference LW markers and therefore used contact-geometry frames. In the paired control, the LW markers were removed so that the same residues were analyzed with fitted standard frames. No atomic coordinates or pair registers were changed.

For PDB entry 3KZ8, a p53 tetramer bound to a 20-base pair response element with four Hoogsteen base pairs, the two optimized axes were compared directly, and minor- and major-groove profiles were aligned by base-pair level. The two 10-base pair half-site repeats were overlaid after mapping corresponding levels; the Hoogsteen sites were retained as positional annotations. For the dataset-level comparison, duplexes containing at least one reference LW tag with an H edge were retained. Path shortening and the mean valid interior bend were calculated for the tagged and tag-removed analyses and compared as paired observations. Paired differences were defined as the value obtained with H-edge tags retained minus that obtained after removal of the same tags. Path shortening and mean interior step-bend were summarized once per duplex. The fraction of negative paired differences was evaluated using an exact one-sided sign test; ties were excluded. The plotted cohort contained $n = 325$ [PDB entries] with valid values in both analyses.

#### S23. Scaled step curvature calculations

For four consecutive axis points,

$$\mathbf{U}_{i-1},\ \mathbf{U}_{i},\ \mathbf{U}_{i+1},\ \mathbf{U}_{i+2},$$

we first calculate curvature at level $i$ by fitting the unique circle through three points:

$$\mathbf{U}_{i-1}, \mathbf{U}_{i}, \mathbf{U}_{i+1}.$$

Its curvature is the inverse circumradius:

$$\kappa_i = \frac{1}{R_i} = \frac{2\|(\mathbf{U}_i - \mathbf{U}_{i-1}) \times (\mathbf{U}_{i+1} - \mathbf{U}_i)\|}{\|\mathbf{U}_i - \mathbf{U}_{i-1}\|\|\mathbf{U}_{i+1} - \mathbf{U}_i\|\|\mathbf{U}_{i+1} - \mathbf{U}_{i-1}\|}.$$

The same calculation using

$$\mathbf{U}_{i}, \mathbf{U}_{i+1}, \mathbf{U}_{i+2}$$

gives $\kappa_{i+1}$. Pasi *et al.* assign curvature to the step $i \rightarrow i+1$ using their geometric mean:

$$C_i = 40\ \text{Å}\sqrt{\kappa_i \kappa_{i+1}}$$

Because $\kappa$ has units of $\text{Å}^{-1}$, multiplying by 40 Å makes $C_i$ dimensionless.

Here are some useful interpretations:
- Straight axis: $C_i = 0$.
- Constant radius of 40 Å: $C_i = 1$.
- Constant radius of 20 Å: $C_i = 2$.
- Larger $C_i$: more sharply curved (kinked) helical axis.

The calculation is invariant to molecular translation or rotation.

#### S24. Warm-start validation

Warm-start and independently initialized global-axis analyses were compared using the same reference topology, frame convention, selected trajectory frames, and numerical convergence settings. A frame was classified as structurally intact when all reference pairs, including both terminal pairs, satisfied the pyCurves coordinate-presence criteria. The warm-start comparison was restricted to the 2,815 intact frames.

Base-pair levels 3–18 were retained for axis comparisons, and curvature steps 3–17 were retained for step-curvature comparisons. Axis-position RMS differences were calculated from matched X- and Y-displacement values. Axis-orientation differences were calculated as angular differences between the matched axis directions. Overall-bend differences used the directions at the retained endpoints. Step-curvature differences were summarized as the median, 95th percentile, and maximum absolute difference over intact frames. The frame with the largest axis-position RMS difference was used for the representative profile comparison.

#### S25. Curves+/Canal and pyCurves wall time benchmark

End-to-end wall time was measured using a 500,000-frame HexABC trajectory supplied as a PDB topology file and an XTC trajectory file. The analyzed duplex contained 20 base pairs, with the strand sequence GCAAACTTGTATATGTGTGC. To evaluate the effect of sampling density, 500, 1,000, 2,500, 5,000, 10,000, 25,000, 50,000, 100,000, 250,000, or 500,000 evenly spaced snapshots were selected from the complete trajectory. For a requested number of snapshots $N$, both workflows used a frame stride of $500{,}000/N$, ensuring that Curves+/Canal and pyCurves processed the same number and distribution of trajectory frames.

The legacy workflow used Curves+ version 3.0nc with Gromacs XTC support and Canal version 1.5. Curves+ was configured with the standard base-reference library and the two-strand topology

```
2 1 -1 0 0
1:20
40:21
```

For each sampling density, the Curves+ trajectory controls were set to itst=1, itnd=500000, and itdel=500000/N. Canal subsequently processed the Curves+ output over base-pair levels 1–20 with both time-series and histogram output enabled. Curves+ and Canal were executed sequentially, and their elapsed times were measured separately using the Bash time command and then summed to obtain the complete Curves+/Canal workflow time. Each run was accepted only when the number of records in the Canal total-bend series equaled the requested number of snapshots.

The pyCurves workflow used the vectorized pycurves-md-batch engine with per-frame output:

```
pycurves-md-batch structure.pdb trajectory.xtc \

    --step STEP \
    --mode per-frame \
    --batch-size 256 \
    --workers WORKERS \
    --output-file pycurves.json
```

where STEP was the same trajectory stride used for Curves+ and WORKERS was set to 1, 2, or 4. The output JSON file was required to be present and nonempty for a run to be accepted. Because the two packages use different data formats, this benchmark compared their complete user-facing workflows, Curves+ trajectory processing followed by Canal analysis, versus pyCurves batched analysis and JSON generation, rather than isolated geometry kernels.

All calculations were performed on the same compute node containing an AMD EPYC 7513 32-core processor and 256 GB of memory. Each combination of snapshot count and worker count was run five times in an independently created temporary working directory. Program startup, trajectory reading, geometric analysis, intermediate or final output writing, and Canal processing were included in the measured wall time. Temporary working directories were deleted only after timing had completed, so cleanup time was excluded. No separate untimed warm-up run was performed by the benchmark scripts.

For Figure 4G, lines and symbols represent the median wall time across the five independent runs, error bars represent the interquartile range, and semi-transparent points represent individual measurements. Speedup in Figure 4H was calculated separately for each snapshot count and worker configuration as

$$\text{speedup} = \frac{\text{median wall time of Curves +/Canal}}{\text{median wall time of pyCurves}}.$$

Values greater than one therefore indicate a shorter end-to-end processing time for pyCurves.

### Supplementary Tables

**Supplementary Table S1. PDB entries for which pyCurves failed to infer an analyzable topology and the corresponding reasons.** These structures was curated into the test data because they have DA/DC/DG/DT residue names within a distance of 4 Å to any protein atom.

| PDB ID | Reason | Description |
| --- | --- | --- |
| 1pfi, 2d7g, 2d7h, 2dwn | Isolated single nucleotides | No chain contained at least two consecutive, fully resolved nucleotides. |
| 1rb8, 2qfj, 3u7h, 4i2b/c/e/g/h, 4iqv/w, 5k83, 5zkm | Incomplete coordinates in ssDNA or short oligonucleotides | Most nucleotides lacked complete base or sugar coordinates, leaving no continuous analyzable strand. |
| 5w35, 8a2q, 8k25 | Insufficient base coordinates in nominal duplexes | Although annotated as duplex DNA, the deposited models lacked enough base atoms to define base frames and infer topology. |

### Supplementary Figures

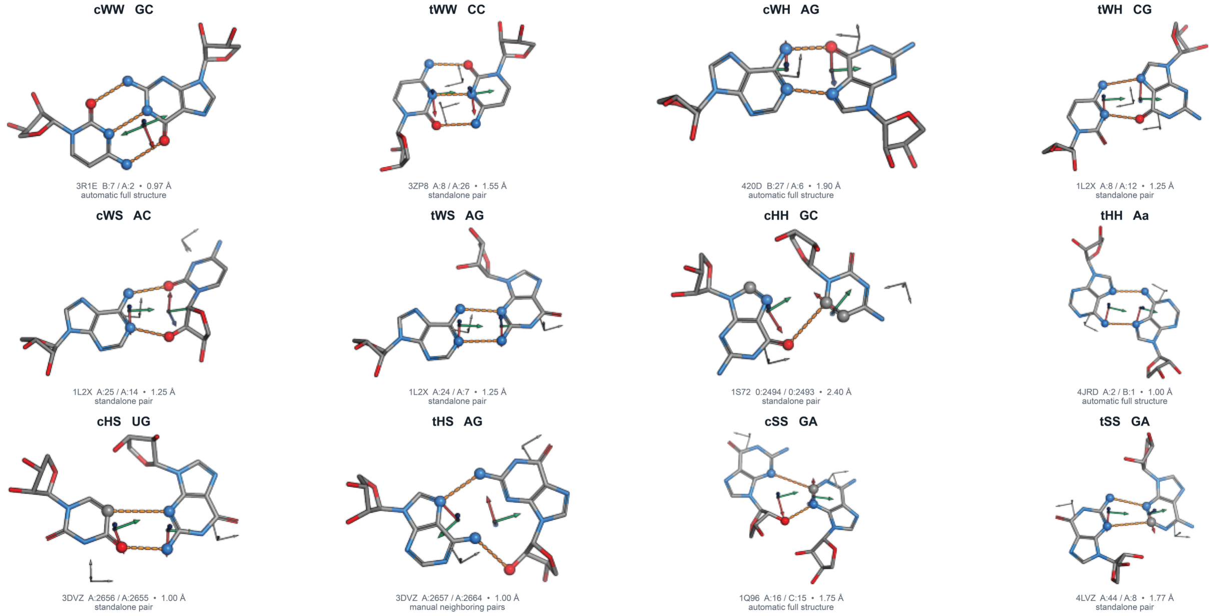


**Supplementary Figure S1. Twelve LW-Exemplars reference frame comparison.**
PDB ID, chain ID, residue numbers, and structure resolution are listed under each exemplar. LW-tag and the bases for the pair are listed on top of each exemplar. Actual base and sugar atoms are rendered. Twelve unordered cis/trans edge combinations are shown here.
’Automatic full structure‘ refers to the triads were extracted from the full structure pyCurves runs.
’Standalone pair‘ means that neighboring bases do not form any pairs, so the sign continuity procedure was not applied to flip triads. Therefore, the $y$-axis is facing from strand 1 to strand 2.
“Manual neighboring pairs” indicates that a manual .INP file was used as the input structure is RNA which was not designed to be automatically annotated in the current implementation.

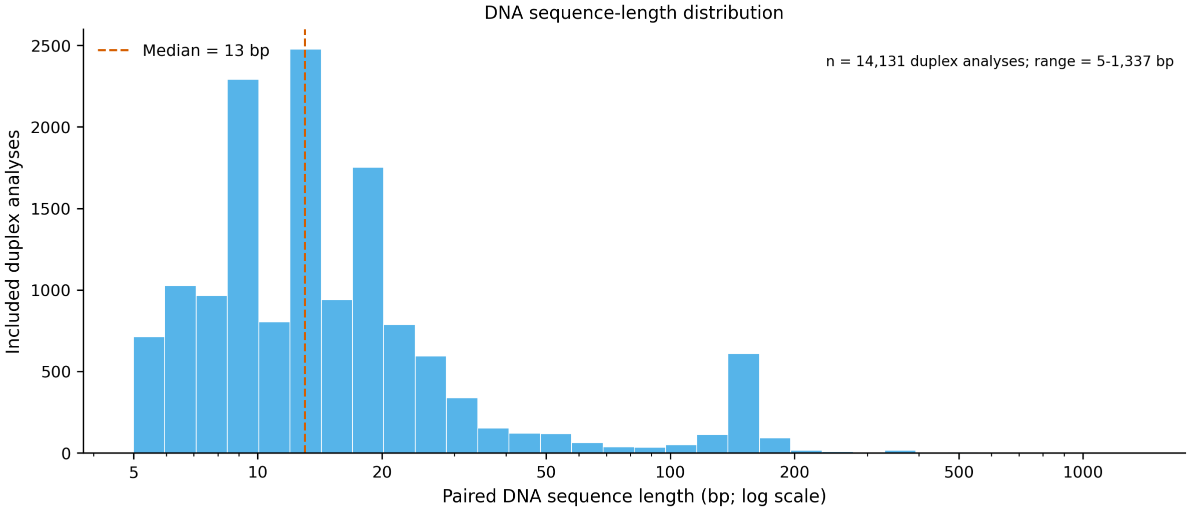


**Supplementary Figure S2. Distribution of DNA length in all analyzed duplexes (5 or more base pairs) from the PDB.**

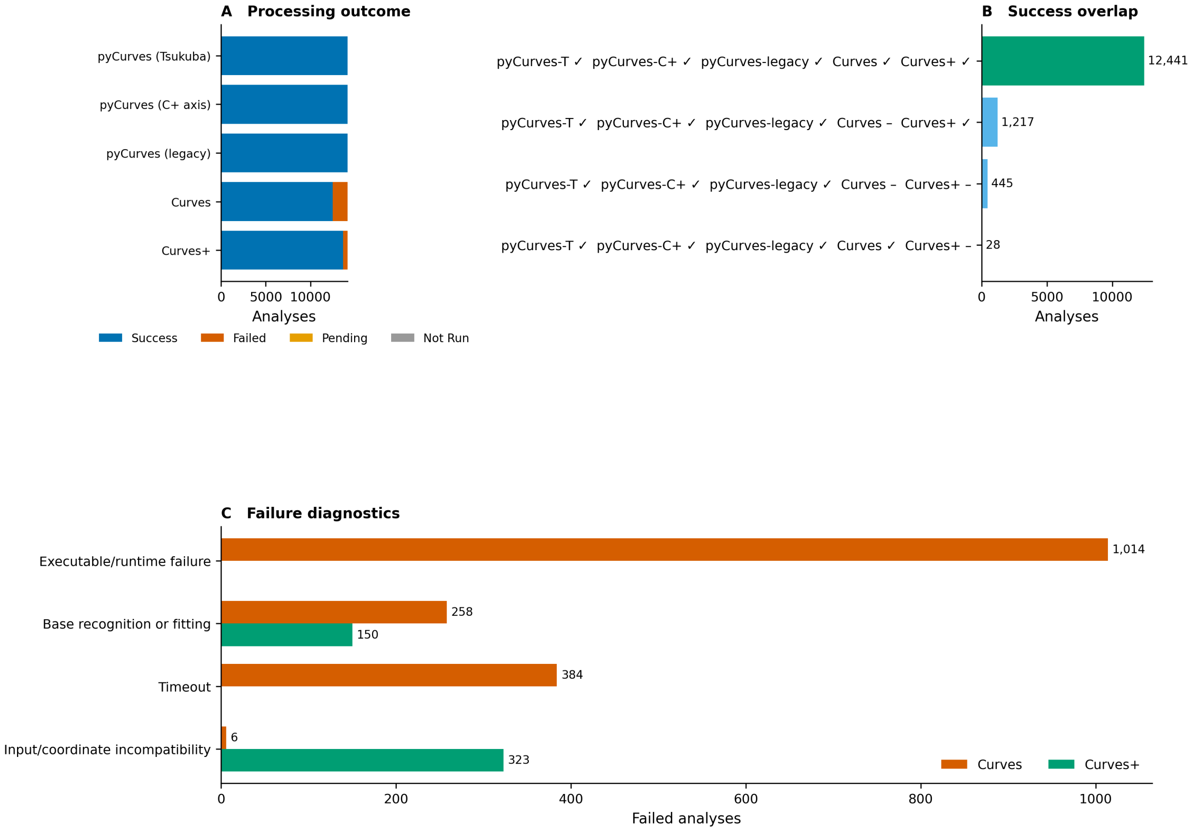


**Supplementary Figure S3. The failure report of Curves and Curves+.** (A) Processing outcome from different software packages and configurations. (B) Overlap of the successful cases. (C) Executable/runtime failure only happens in Curves that threw a ’segmentation fault‘ or failed to process the input file. Base recognition or fitting happened in both Curves and Curves+ because the structure contains non-standard bases. Timeouts occurred only for Curves and were associated with slow convergence of its iterative global-axis minimization. Input/coordinate incompatibility happened in Curves+ largely due to the input file size limitation of 80 characters per line.

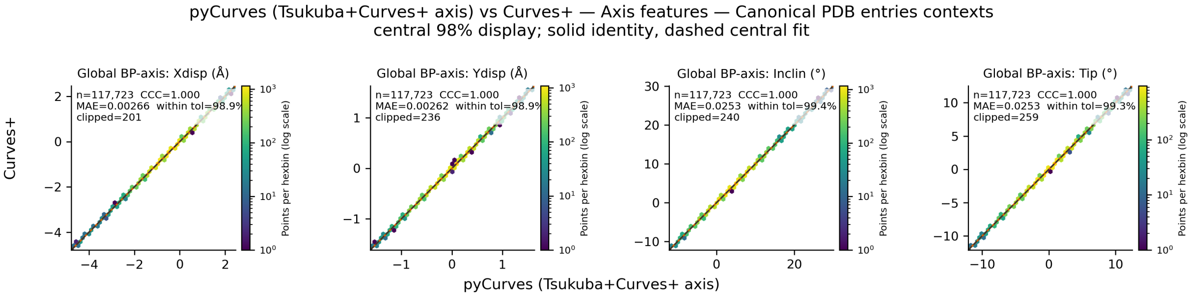


**Supplementary Figure S4. Comparison of pyCurves in [Tsukuba/standard reference frame convention and Curves+ axis convention (local axis smoothing)], with Curves+, for the helical axis features.**

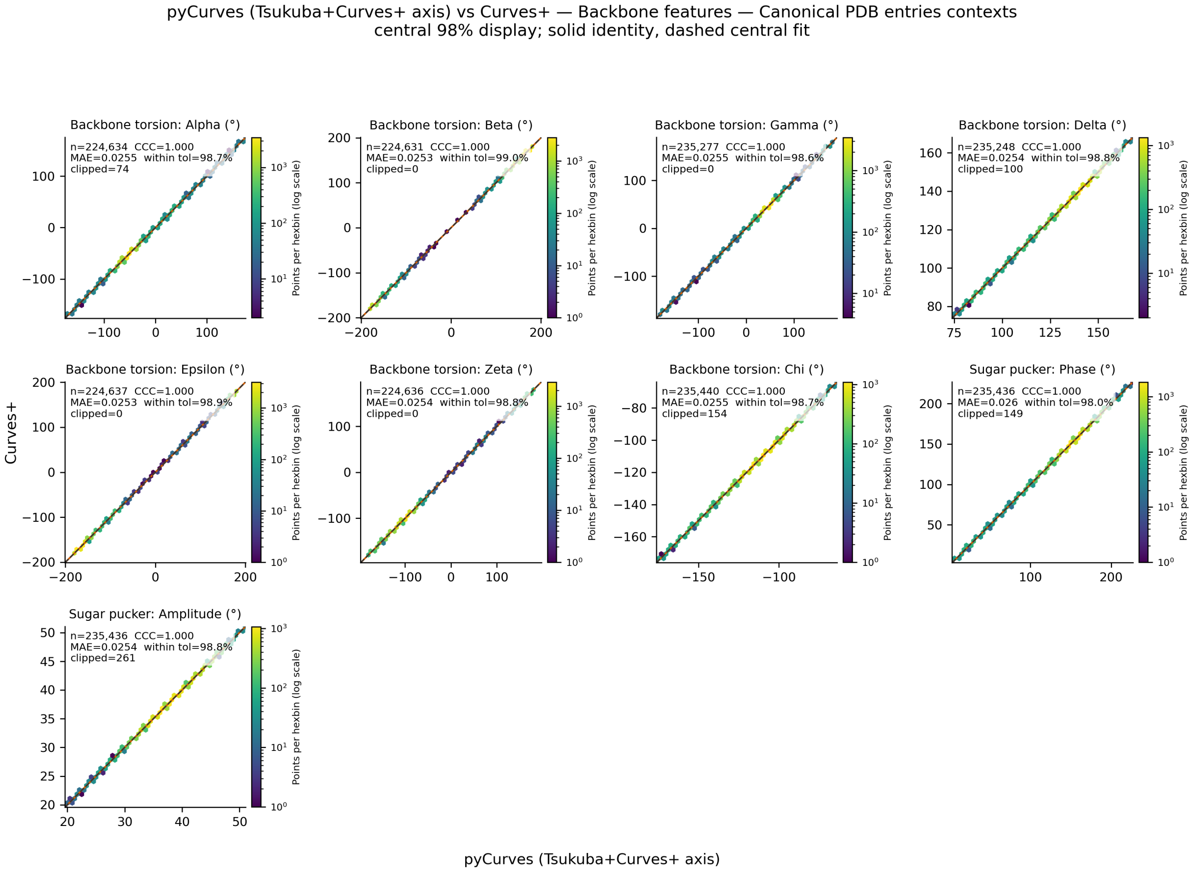


**Supplementary Figure S5. Comparison of pyCurves in [Tsukuba/standard reference frame convention and Curves+ axis convention (local axis smoothing)], with Curves+, for the backbone features.**

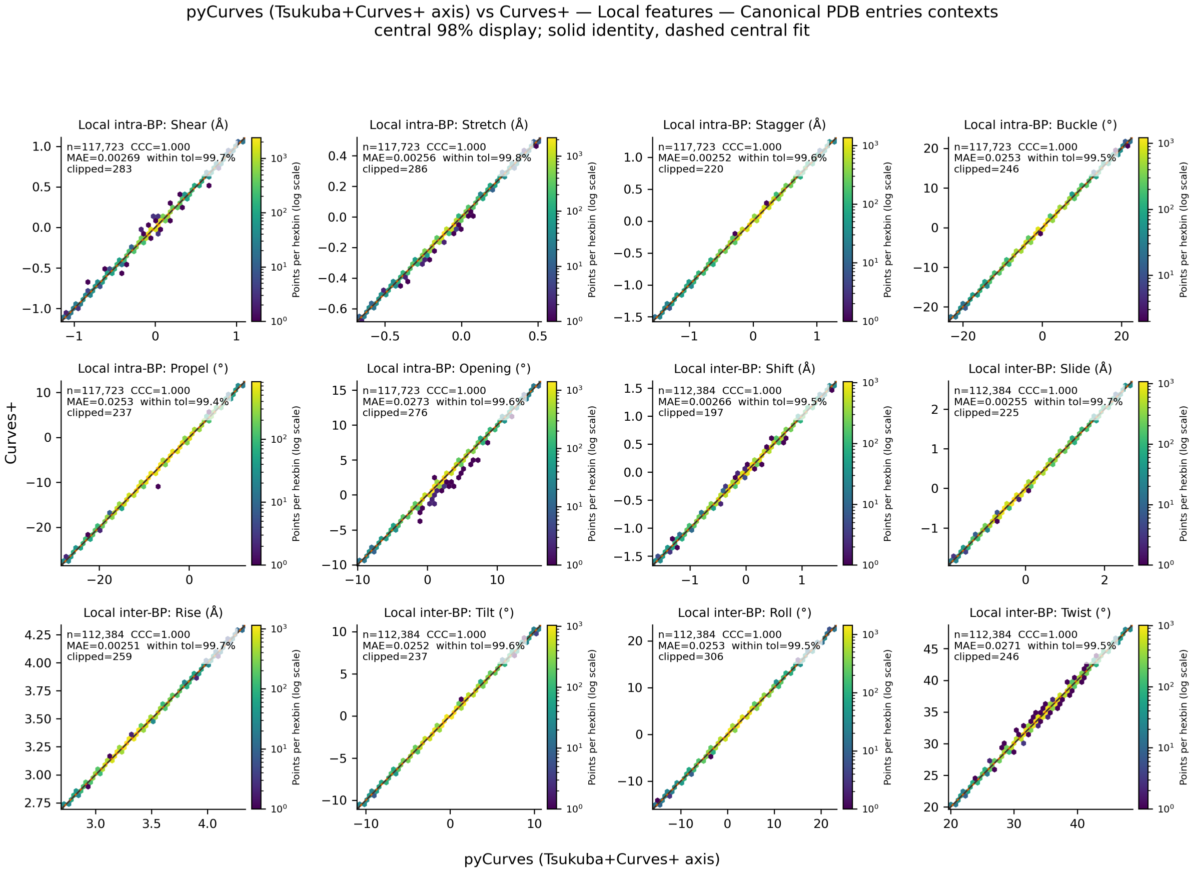


**Supplementary Figure S6. Comparison of pyCurves in [Tsukuba/standard reference frame convention and Curves+ axis convention (local axis smoothing)], with Curves+, for the helical shape features.**

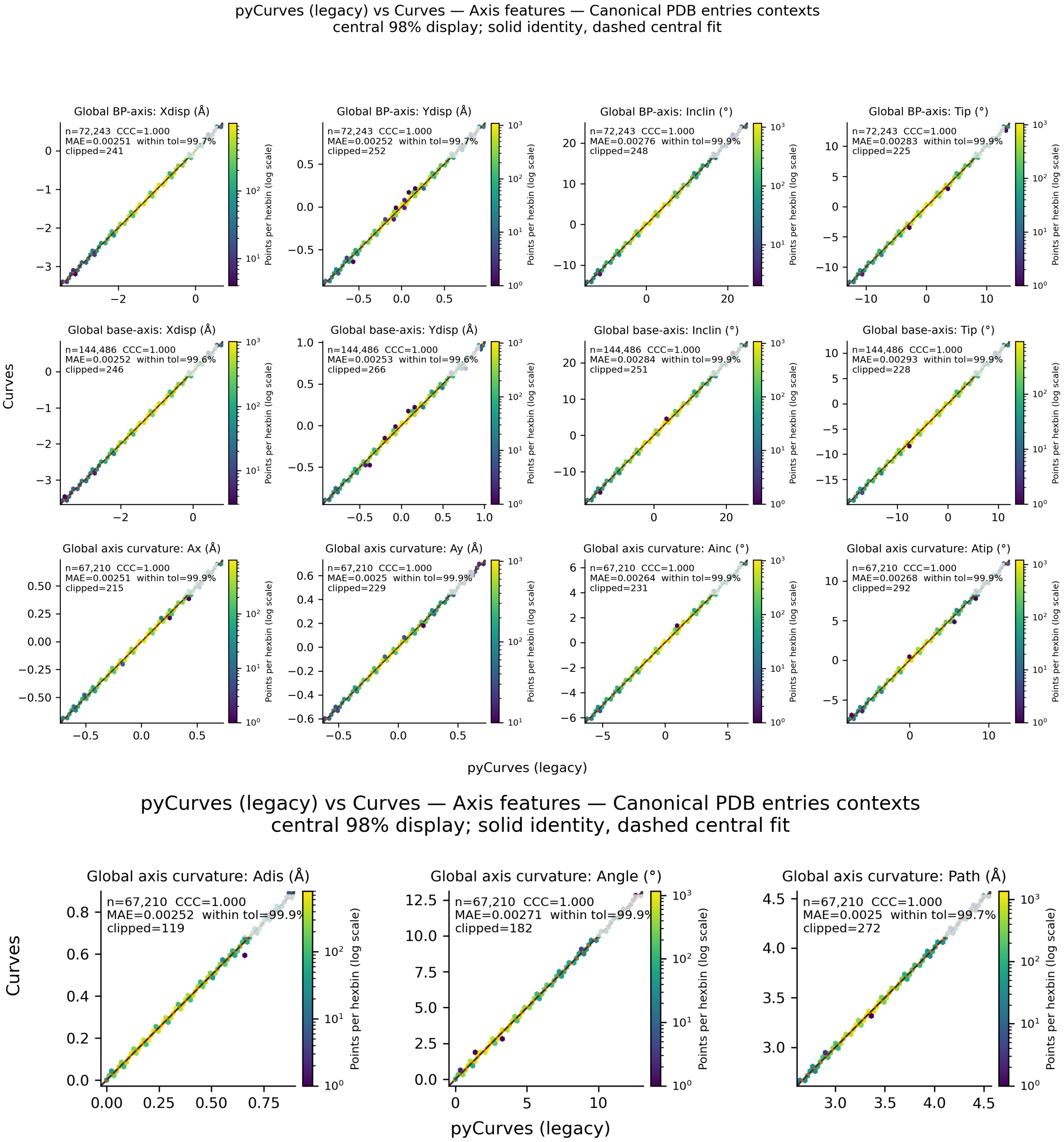


**Supplementary Figure S7. Comparison of pyCurves in [legacy reference frame convention and legacy axis convention (global axis optimization)], with Curves, for the helical axis features.**

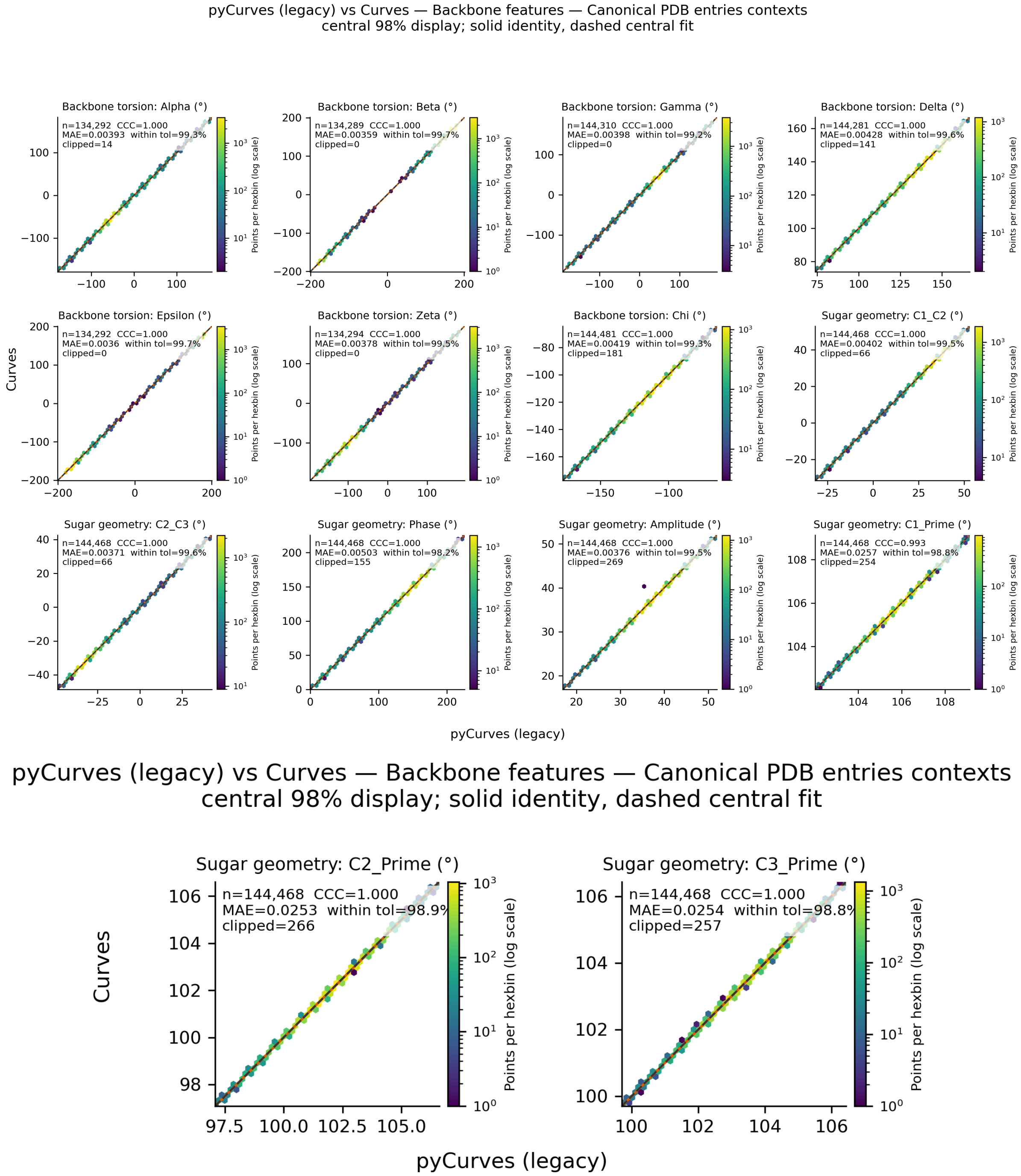


**Supplementary Figure S8. Comparison of pyCurves in [legacy reference frame convention and legacy axis convention (global axis optimization)], with Curves, for backbone features.**

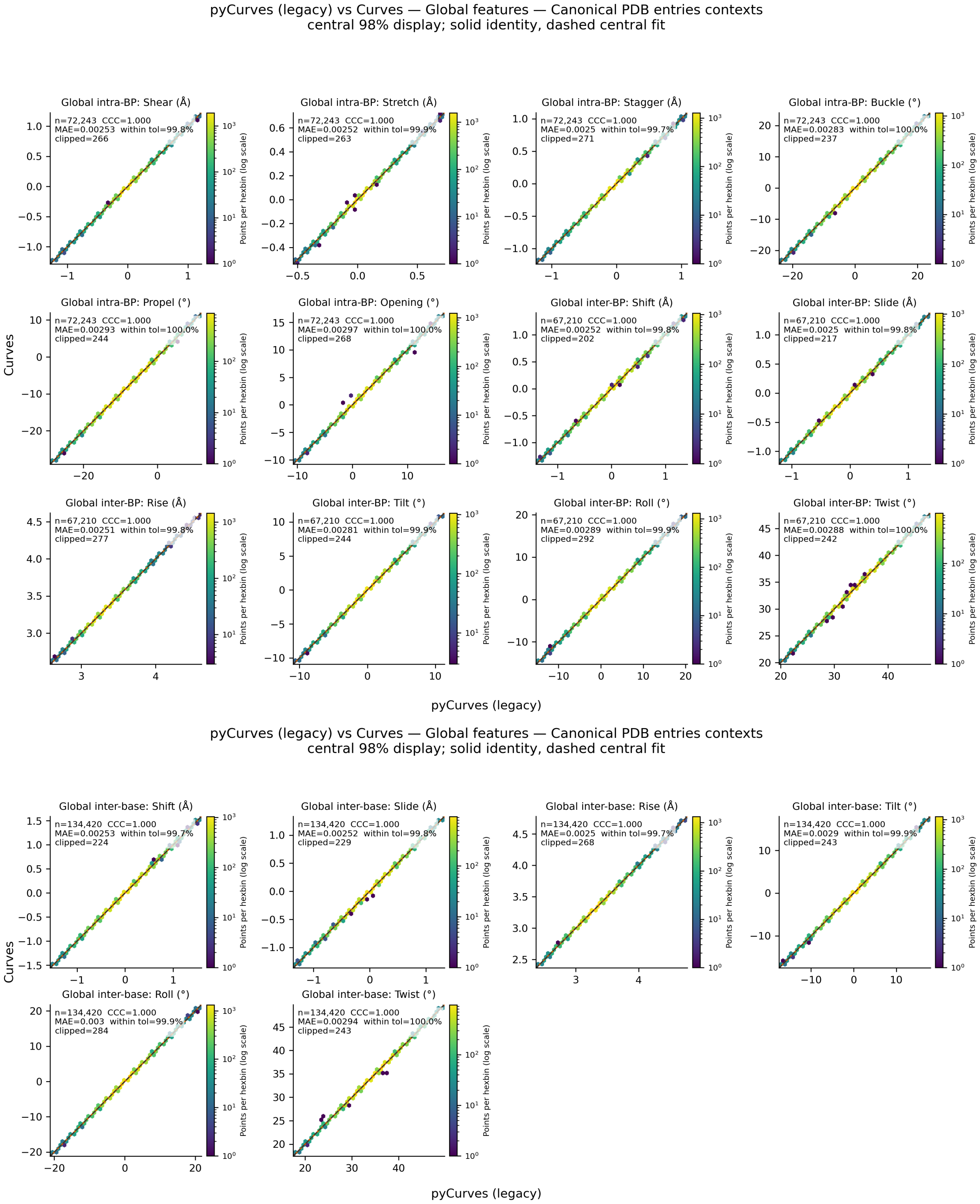


**Supplementary Figure S9. Comparison of pyCurves in [legacy reference frame convention and legacy axis convention (global axis optimization)], with Curves, for global helical shape features.**

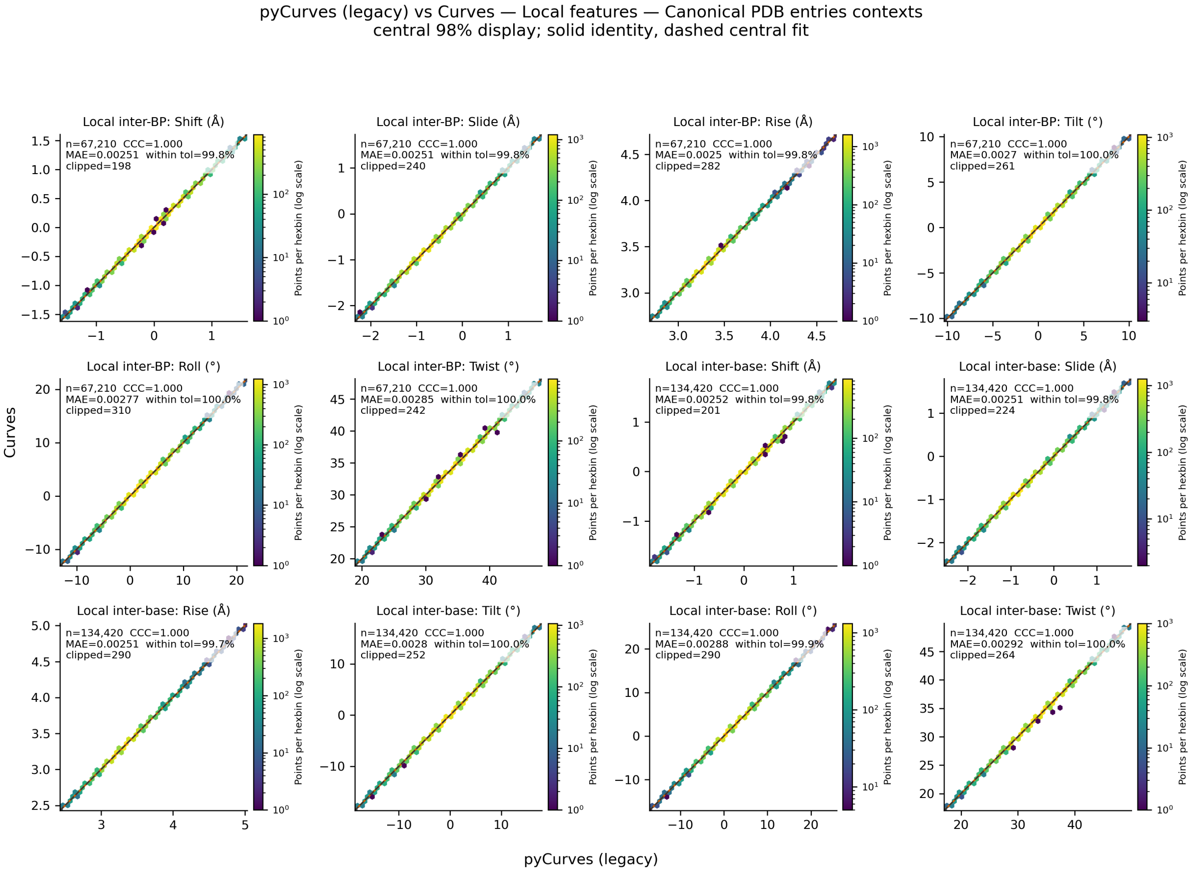


**Supplementary Figure S10. Comparison of pyCurves in [legacy reference frame convention and legacy axis convention (global axis optimization)], with Curves, for local helical shape features.**

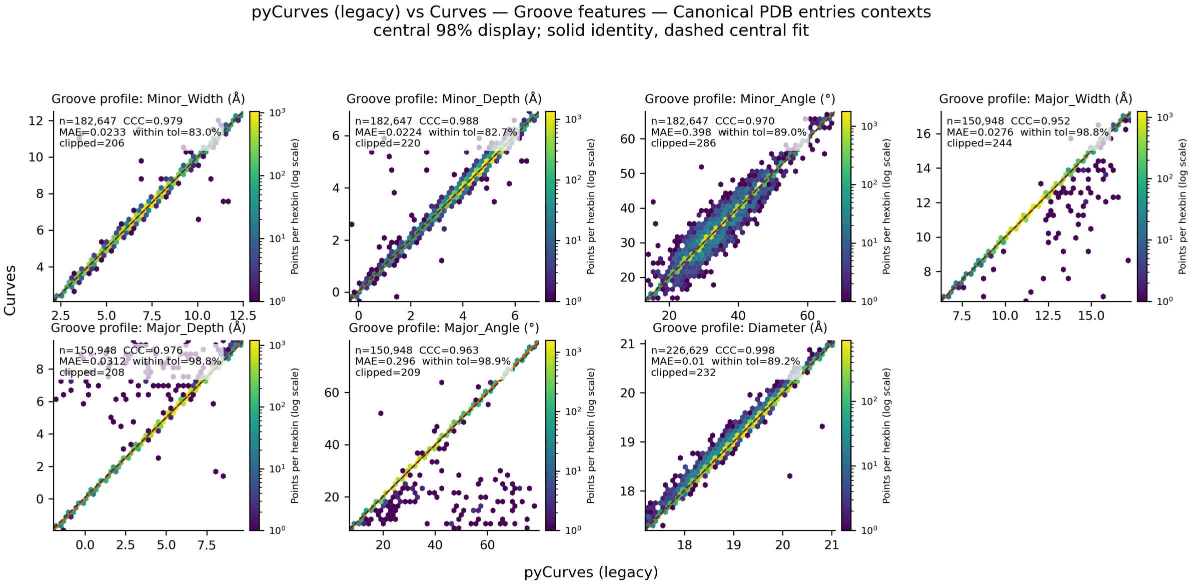


**Supplementary Figure S11. Comparison of pyCurves in [legacy reference frame convention and legacy axis convention (global axis optimization)], with Curves, for groove features.**

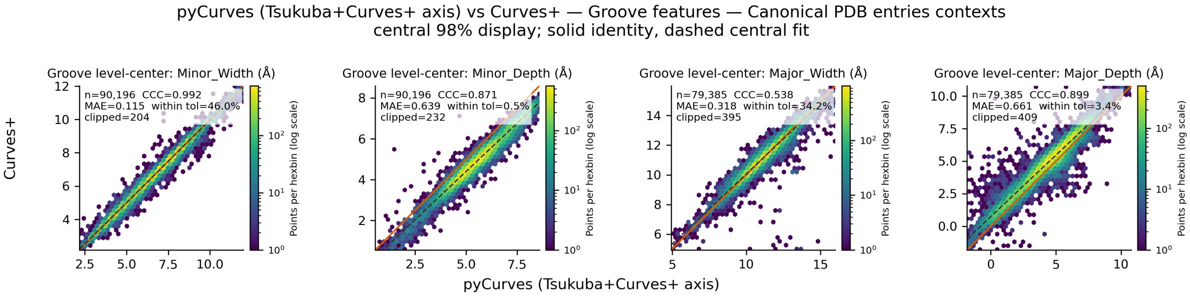


**Supplementary Figure S12. Comparison of pyCurves in [Tsukuba/standard reference frame convention and Curves+ axis convention (local axis smoothing)], with Curves+, for groove features.**

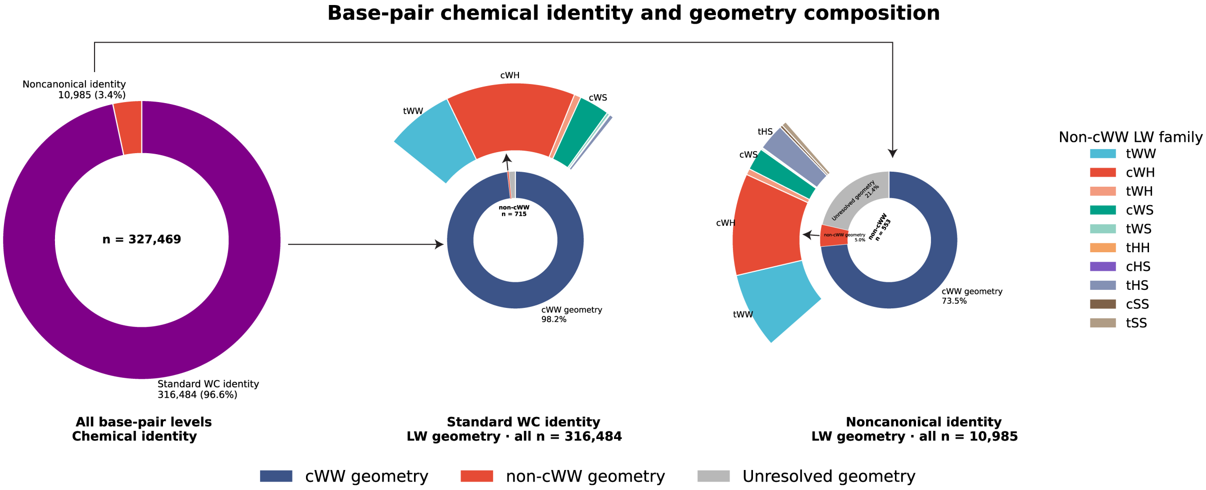


**Supplementary Figure S13. Base pair classification determined by pyCurves automatic topology inference.** Among 327,469 base pair levels resolved from 14,131 DNA duplexes gathered from the PDB, 96.6% have standard Watson–Crick identities (A–T and C–G pair). Among the standard WC identity pairs, 715 of them form non-Watson–Crick hydrogen bonds. Non-cWW geometry was more frequent among noncanonical identities than among canonical identities.

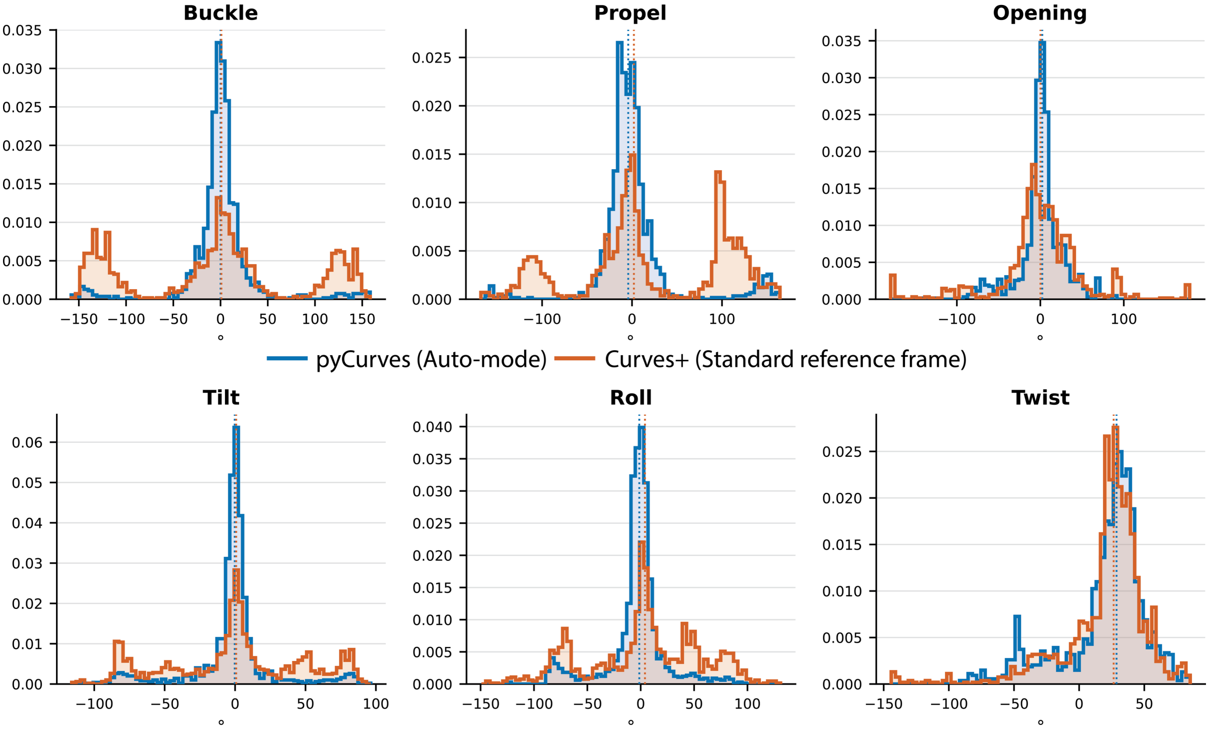



**Supplementary Figure S14. Distributions of rotational rigid-body parameters at noncanonical base-pair positions.** The top row shows intra-pair Buckle, Propeller, and Opening, and the bottom row shows Tilt, Roll, and Twist for adjacent steps. Histograms were normalized to unit area. Blue distributions show pyCurves values obtained with automatically selected contact-geometry frames, whereas orange distributions show Curves+ values obtained with standard base frames. Dotted vertical lines indicate the corresponding medians. For each parameter, the displayed range spans the combined $1^{st}$–$99^{th}$ percentiles of the two distributions.

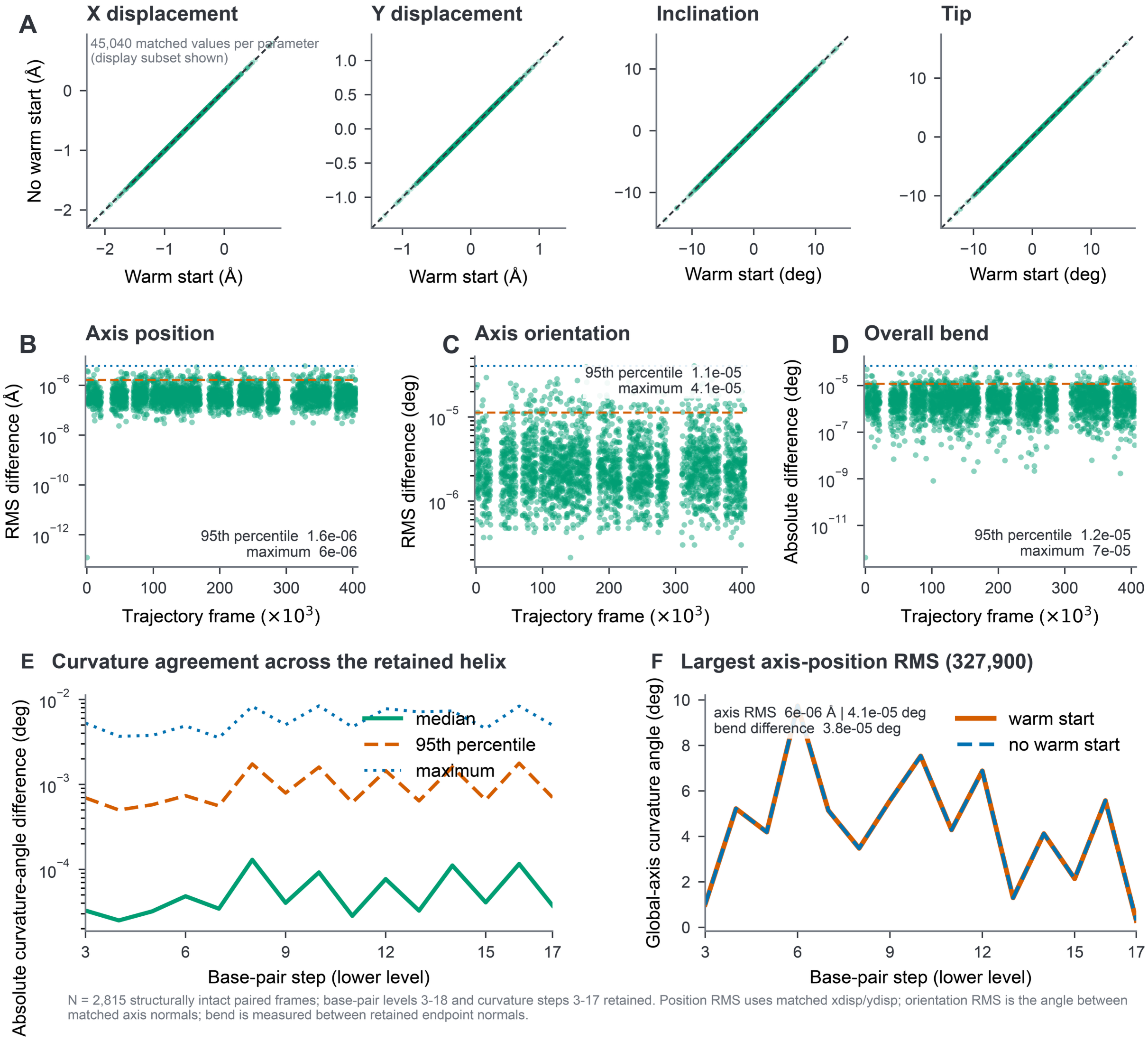


**Supplementary Figure S15. Effect of initialization on global helical-axis optimization.** Warm start uses the optimized helical-axis points from the preceding trajectory frame as the initial coordinates, whereas no warm start uses the regular initialization independently for each frame. Only the 2,815 structurally intact frames were analyzed; terminal base-pair levels were excluded. **(A)** Comparison of the global helical-axis shape parameters, X displacement, Y displacement, inclination, and tip, obtained with the two initialization schemes. Points fall along the identity line; each panel shows a representative subset of the 45,040 matched values per parameter. **(B–D)** Frame-resolved differences in axis position, axis orientation, and overall bend, respectively. Dashed and dotted horizontal lines denote the $95^{th}$ percentile and maximum difference. **(E)** Step-resolved absolute difference in global-axis curvature angle, shown as the median, $95^{th}$ percentile, and maximum across intact frames. **(F)** Curvature profiles for the intact frame with the largest axis-position RMS difference, illustrating that the two optimized axes remain indistinguishable at plotting resolution. Position RMS was calculated from matched X and Y displacements, orientation RMS from the angular difference between matched axis normals, and overall bend from the angle between the axis normals at the retained endpoints. Base-pair levels 3–18 and curvature steps 3–17 were included. Overall, warm-start and regular initialization converged to numerically equivalent global helical axes for intact DNA structures.
